# Kidney injury stimulates compositionally distinct lipid droplets in the proximal tubule

**DOI:** 10.64898/2026.12.09.772656

**Authors:** Chetana Jadhav, Jose Garza, Siddhant Garg, Isabella Null, Mina Rasouli, Matthew Seiber, Andrea Venable, Kyle Feola, Ricardo Monroy, Tatyana McCoy, Jillian Ball, Jeffrey McDonald, Gonçalo Dias do Vale, W. Mike Henne, Sarah Huen

## Abstract

Lipid droplet (LD) accumulation is observed in many kidney diseases, including acute kidney injury (AKI), yet little is known about the biology of renal LDs. Furthermore, whether kidney LDs exhibit context-dependent signature as seen in other tissues remains underexplored. To investigate renal LD heterogeneity, we profiled the lipidomes, proteomes, spatial distributions, and organelle contacts of LDs formed in response to two stimuli: ischemia/reperfusion injury (IRI), a mouse model of AKI, and nutritional fasting. IRI-induced LDs were large, morphologically heterogeneous, and enriched in an injury susceptible region called the corticomedullary junction. In contrast, fasting-induced LDs were smaller and more uniformly distributed across the kidney cortex. IRI-induced LDs displayed distinct lipid and protein signatures associated with polyunsaturated fatty acid (PUFA) turnover when compared to fasting-induced LDs. Lipidomics revealed decreased PUFA phospholipids and neutral lipids in LDs from IRI kidneys and isolated LDs. Consistent with this, proteomic analysis of isolated LDs demonstrated enrichment of PUFA-processing enzymes, including cPLA2G4A, LPCAT3, and ACSL4. In contrast, fasting-induced LDs had higher levels of PLIN5, a reported LD–mitochondrial tether, and exhibited more LD–mitochondrial contacts. These contacts were associated with enhanced mitochondrial fatty acid oxidation capacity during fasting. Collectively, our findings show that LD signatures differ based both on tissue type and stimulus, with distinct stress cues generating compositionally unique renal LD populations. Furthermore, we identify IRI-induced LDs are enriched with proteins involved in PUFA turnover including cPLA2, and fasting-induced LDs enriched with PLIN5 associated with increased mitochondrial bioenergetics.

## Introduction

Lipid droplets (LDs) are dynamic intracellular organelles that play essential roles in cellular lipid and energy homeostasis. Although LDs were historically considered passive storage compartments for excess cellular fat, they have more recently been recognized as metabolically active organelles that regulate lipid trafficking, energy production, membrane synthesis, and cellular signaling^1,2^. LDs are present in nearly all cell types from yeast to mammals, and consist of a hydrophobic core of neutral lipids, primarily triglycerides (TGs) and cholesteryl esters. Unlike traditional membrane-bound organelles that are contained within a lipid bilayer, LDs are surrounded by a phospholipid monolayer that is studded with a plethora of proteins. The most canonical proteins on the droplet surface are the members of the perilipin family (PLIN 1-5), which regulate LD formation, growth, degradation, and interactions with other cellular organelles^3,4^. Beyond the PLIN family proteins, there are many proteins that have been shown to localize to LDs and affect their dynamics in a cell type specific manner^5^.

LDs have been extensively investigated in tissues involved in lipid storage and metabolism, particularly the adipose and liver. In white adipocytes, LDs serve as the primary storage site for energy-rich TGs, often forming a large, unilocular droplet that occupies most of the cell volume^6^. In contrast, hepatocytes typically contain multiple smaller, dynamic LDs that regulate lipid storage, fatty acid metabolism, and the availability of lipids for very-low-density lipoprotein production^7^. Although these tissues have provided substantial insight into LD biology, their formation and function in other metabolically active tissues remains poorly understood^2,8,9^.

In addition to modulating their proteome, LDs also interact with other intracellular organelles through membrane contact sites^1,9^. These specialized interactions are often mediated by tether proteins and lipid transfer proteins that facilitate the exchange of lipids and other metabolites between organelles. LDs have been shown to establish contact sites with several organelles, including mitochondria, peroxisomes, and lysosomes^1,3,10^. LD interactions with mitochondria are thought to facilitate the transfer of fatty acids that can be utilized for mitochondrial β-oxidation and energy production^10–12^, however these interactions are highly dependent on cell type and stimulus^13–16^. Furthermore, whether mitochondria with extensive LD-mitochondrial contacts are sites of active fatty acid oxidation (FAO) remains unclear for certain tissue types^13,17^. As such, a critical knowledge gap in the field is to better characterize LD-mitochondrial interactions in tissues such as the kidney, and how they relate to the tissue’s bioenergetic states.

The neutral lipid and phospholipid composition of LDs may also influence their function in cellular lipid metabolism, signaling, and protection against oxidative stress. In particular, polyunsaturated fatty acids (PUFAs), such as arachidonic acid and linoleic acid, can serve as precursors for bioactive lipid mediators involved in inflammation and cellular signaling^18,19^. However, their high degree of unsaturation also increases their susceptibility to lipid peroxidation. By sequestering PUFAs within their neutral lipid core, LDs may limit their incorporation into membrane phospholipids, thereby reducing susceptibility to oxidative damage while preserving a reservoir of fatty acids for subsequent mobilization^20–22^.

The kidney is a highly metabolically active organ that depends substantially on FAO, particularly within proximal tubular epithelial cells^23^, to meet the energetic demands associated with solute transport and reabsorption. Under normal physiological conditions, renal lipid metabolism is tightly regulated to maintain cellular energy production and lipid homeostasis. However, LD accumulation has been documented in several renal disease conditions, including ischemia-reperfusion injury (IRI), diabetic kidney disease, Alport syndrome, and chronic kidney disease (CKD)^24–29^. Despite increasing evidence linking LD accumulation to kidney disease, LD functions in renal cells are generally understudied. Furthermore, whether LDs exhibit cell-type specificity, or serve context-dependent roles in the kidney during injury or other stimuli such as fasting, remains unclear.

Here, we address these knowledge gaps by isolating kidney LDs stimulated by different stress conditions and biochemically profiling their proteomes and lipidomes. We find that the LD proteome and lipidome diverges significantly based on the stimulus driving renal LD accumulation. Using proteomics, we identified proteins that localize to fasting-induced LDs, including the perilipin PLIN5, which was associated with LD-mitochondrial crosstalk. In line with this, we find fasting promoted LD-mitochondrial contacts in kidney proximal tubules, and boosted FAO activity. In contrast, using an IRI model for acute kidney injury, we find injury-induced LDs displayed different protein and lipid profiles than fasting, including the enrichment of PUFA mobilizing enzymes, which correlated with depleted PUFA acyl chains in the LD lipidome. LD spatial patterning was also distinct in fasting or IRI conditions across the kidney, underscoring context specific roles for LDs in the kidney in response to fasting or injury. Altogether this study holistically profiled the LDs formed in kidney tissues and identified stimuli specific characteristics of LDs formed during kidney injury.

## Results

### Lipid Droplets (LDs) accumulate in kidney tissue in response to distinct stimuli

Though traditionally studied in the adipose or liver, lipid droplets (LDs) are now appreciated to accumulate in nearly all examined tissues in response to various stimuli, including nutrient deprivation and oxidative stress^1,30,31^. Whether these LDs exhibit similar functions in other tissues as they do in the liver or adipose remains an unresolved question. While LDs are known to accumulate in the kidney in response to a variety of conditions^25,26,32,33^, a comprehensive analysis of their proteome and lipidome has not, to our knowledge, been conducted. To investigate this, we sought to establish a model in the murine kidney to study LD accumulation under two distinct stimuli previously found to promote LD accumulation: fasting and ischemia reperfusion injury (IRI)^25,33^. LD accumulation was measured in each stress condition as well as their respective control conditions, *ad libitum* fed and uninjured sham surgery. To validate LD accumulation in kidney tissue, kidney sections were stained with a neutral lipid stain, Oil-Red-O (**Figure 1a**). We observed that, in line with published literature^28,33,34^, LDs were lowly abundant in basal conditions. However, in both fasting and IRI, LDs accumulated within kidney tubules. As seen in the insets of tubule cross sections, LDs accumulated on the basolateral surface of the kidney tubule, i.e. facing the blood. (**Figure S1a**).

**Figure 1:**
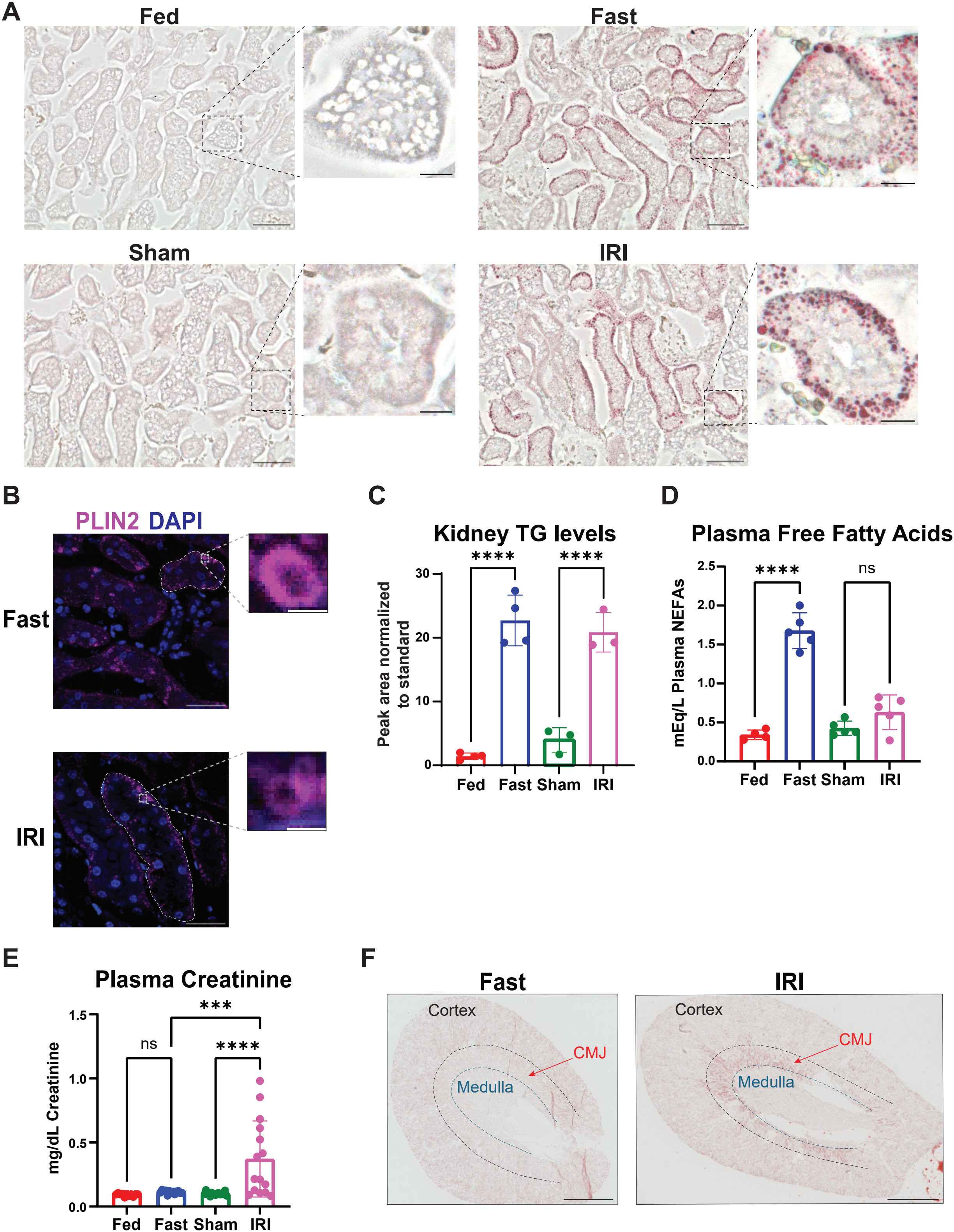
Lipid Droplets (LDs) accumulate in kidney tissue under distinct stress conditions. **a.** Kidney tissues were stained with Oil-Red-O. Scale bar represents 50 µm. Insets show a cross section of a single tubule within the kidney. Scale bar for insets represents 10 µm. **b**. Immunostaining for PLIN2 (magenta) and DAPI (blue). Scale bar represents 30 µM. Insets represent individual LDs. Scale bar for insets represents 2 µm. White dotted lines denote representative tubules. **c**. Triglyceride (TG) levels from whole kidney tissue between all conditions measured via LC-MS/MS. Fed, Fast n=4; Sham, IRI n=3. **d**. Plasma free fatty acid levels across all conditions measured via enzymatic colorimetric assay. Fed n=4; Fast, Sham, IRI n=5. **e**. Plasma creatinine levels across all conditions measured via capillary electrophoresis. Fed n=11; Fast n=13; Sham n=17; Fast n=15. **f**. Full tissue scan of kidney stained with Oil-Red-O. Area above black dotted line indicates cortex; area below blue dotted line indicates medulla. Red area indicates corticomedullary junction (CMJ), Scale bar 1 mm. Data expressed as Mean±SD, ∗∗∗∗ P<0.0001, ∗∗∗ P<0.001, ns, not significant; ordinary one-way ANOVA with Sidak’s multiple comparisons test (C-E).

LDs are comprised of a phospholipid monolayer studded with a plethora of proteins, encompassing a neutral lipid core^1,2^. To confirm that these structures are *bona fide* LDs, we next immunostained for Perilipin-2 (PLIN2), a canonical LD coating protein (**Figure 1b**). We observed halo-like staining of PLIN2 on the basolateral surface of tubules by confocal microscopy which is characteristic of LD coating proteins. In addition, we observed a significant increase in triglyceride (TG), but not cholesterol ester levels, in the kidney tissue in both fasting and IRI stress (**Figure 1c, Figure S1b-d**). Finally, we conducted transmission electron microscopy (TEM) of kidney tissues to confirm LD architecture at high resolution. As expected, TEM confirmed the presence of LDs in kidney tissue under stress, but not in basal conditions (**Figure S1e**).

It has been demonstrated that fasting-induced LD accumulation in the kidney correlates with an increase in plasma concentrations of free fatty acids^33^. This suggests that during fasting, LD neutral lipids may be sourced from externally derived circulating free fatty acids. To test whether the same occurs during IRI stress, we assessed the plasma free fatty acids in mice subjected to a 24 hour fast or IRI stress. We observed that while fasting induced an increase in circulating free fatty acids, IRI did not significantly increase circulating free fatty acid levels (**Figure 1d**). An additional difference between both conditions is that during IRI, kidney injury is induced, which is reflected by an increase in plasma creatinine levels^35,36^. In contrast, fasting did not result in an increase in plasma creatinine levels (**Figure 1e**), suggesting 24 hours of fasting does not cause kidney injury. Together, these data define two distinct conditions, both of which cause an accumulation of LDs in kidney tubules.

### IRI and fasting result in differential LD morphology and spatial patterning in the kidneys

Capitalizing on these distinct stimuli that trigger LD accumulation, we next assessed LD spatial patterning across the kidney tissue in response to fasting or IRI by scanning a cross section of the entire kidney stained with Oil-Red-O (**composite image shown in Figure 1f**). Surprisingly, we saw that the LD accumulation pattern was distinct between the two conditions. Of note, in the IRI condition more LDs accumulated as striations across the kidney, particularly in a region of the kidney between the cortex and medulla known as the corticomedullary junction (CMJ). Notably, the CMJ region of the kidney is highly susceptible to injury^37,38^. Thus, our data suggest that under IRI stress LDs accumulate in an injury susceptible region.

From the tissue scans, we noted that LDs in the cortex generally accumulated adjacent to the basolateral kidney tubule surface in both fasting and IRI (**Figure 2a, Figure S1a**). However, in the CMJ region, while tubules maintained the basolateral LD accumulation during fasting, IRI resulted in LD accumulation throughout the cell (**Figure 2b**). LDs also appeared larger in size in the CMJ region of IRI kidney tissue. TEM imaging of IRI kidneys revealed numerous injured tubules with damaged cells sloughed off into the tubular lumen, in which large LDs were observed (**Figure S2a-b**). Indeed, quantification of Oil-Red-O-stained kidney tissue confirmed that while the cortex of IRI and fasting kidneys had a comparable LD count, the CMJ region had more LDs in IRI tissue (**Figure 2c**). In addition, LDs were larger on average in IRI tissue. There was a modest size increase of LDs in the cortex between IRI (mean LD area of 0.69 μm^2^) and fast (mean LD area of 0.54 μm^2^), however in the CMJ region the average LD area was about double the size in IRI (mean LD area 1.26 μm^2^) as in fast (mean LD area 0.607 μm^2^) (**Figure 2d, e**). IRI tissue also displayed some very large LDs (i.e. ≥3 μm^2^) (**Figure S2c**). Taken together, these data indicate that fasting kidney LDs are typically smaller, generally polarized to the basolateral surfaces of kidney tubules, and homogeneously distributed throughout the cortex. In contrast, IRI-induced LDs are more variable in size and spatial orientation, particularly enriched in injury-susceptible regions.

**Figure 2:**
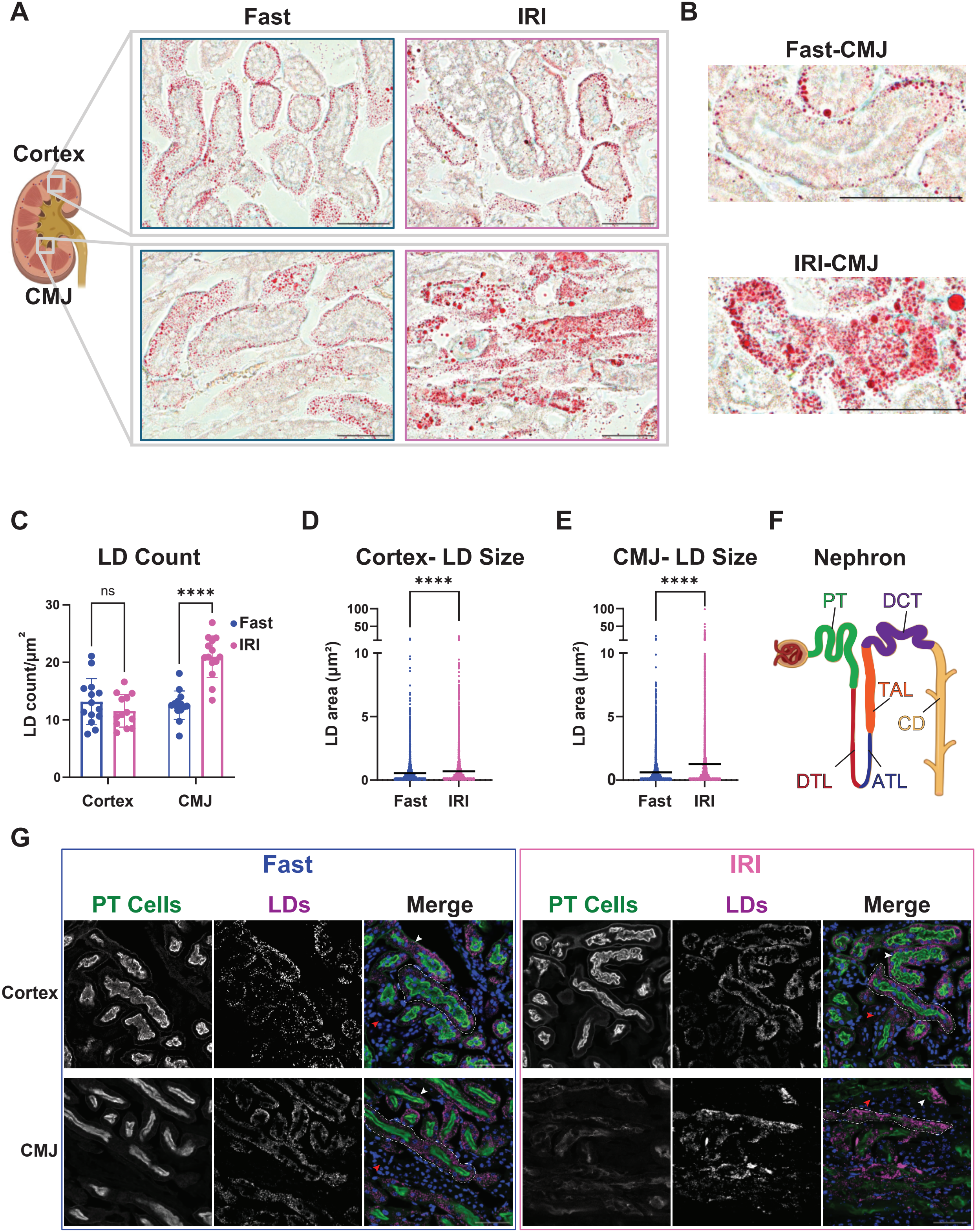
IRI and fasting result in differential LD morphology and spatial patterning in the kidneys. **a.** Images of kidney tissue stained with Oil-Red-O taken from the cortex and CMJ. Scale bar represents 50 µm. **b**. Higher power images of single kidney tubule from the CMJ stained with Oil-Red-O. Scale bar represents 50 µm. **c**. The number of LDs per tubule area in both cortex and CMJ for both stimuli. Fast cortex, Fast CMJ, IRI CMJ tubules quantified n= 14; IRI cortex tubules quantified n= 13; Fast, IRI mice per group N=3. **d-e.** Individual LD size in (d) cortex or (e) CMJ for both stimuli. Black bar indicates mean LD size. (d) Fast cortex images quantified n=11540, IRI cortex images quantified n= 9434 (e) Fast CMJ images quantified n=10869, IRI CMJ images quantified n= 18165; Fast, IRI mice per group N=3. **f.** Simplified schematic of the heterogeneous renal tubular epithelium, not all cell types shown. PT=proximal tubule, DTL= descending thin loop, ATL=ascending thin loop, TAL=thick ascending limb, DCT=distal convoluted tubule, CD=collecting duct. **g.** Brush borders of proximal tubule (PT) cells stained with lotus lectin (green) and LD stained with Oil-Red-O (magenta). Samples were also stained with DAPI (blue) to mark cell nuclei. White arrowhead indicates LD positive; PT cells. Red arrowhead indicates LD negative; non-PT cells. Dotted lines denote representative tubules. Scale bar represents 50 µm. Data expressed as Mean±SD, ∗∗∗∗ P<0.0001, ns (not significant); two-way ANOVA with Sidak’s multiple comparisons test (C), two-sided, unpaired t test (D-E).

Kidney tissue is highly heterogenous in nature and comprised of multiple tubular segments and cell types^39^(**Figure 2f**). Immunostaining revealed that LDs accumulated in the proximal tubule in both fasting and IRI conditions (**Figure 2g, Figure S2d**). This is consistent with proximal tubular preference for fatty acid utilization for fuel as well as vulnerability to ischemic and nephrotoxic insults, particularly in the late S3 segment^38,40^. This further exemplifies the high specificity of LD accumulation in injury susceptible cell types.

### The kidney LD proteome diverges from the canonical liver LD proteome

LD proteins have been shown to influence LD dynamics and function across a variety of cellular contexts^1–3^. The LD proteome has been extensively studied in tissues such as adipose and hepatic tissue, and there is a growing interest in characterizing the proteome of other tissue types^9,41,42^. Despite this, the proteome of kidney LDs is comparatively understudied. To address this, we isolated LDs from murine kidney tissue by adapting a previously published protocol for liver LD isolation^43^ (**Figure 3a**). In parallel, LDs were isolated from murine liver tissue using the original, unmodified liver LD isolation protocol as a comparative control.

**Figure 3:**
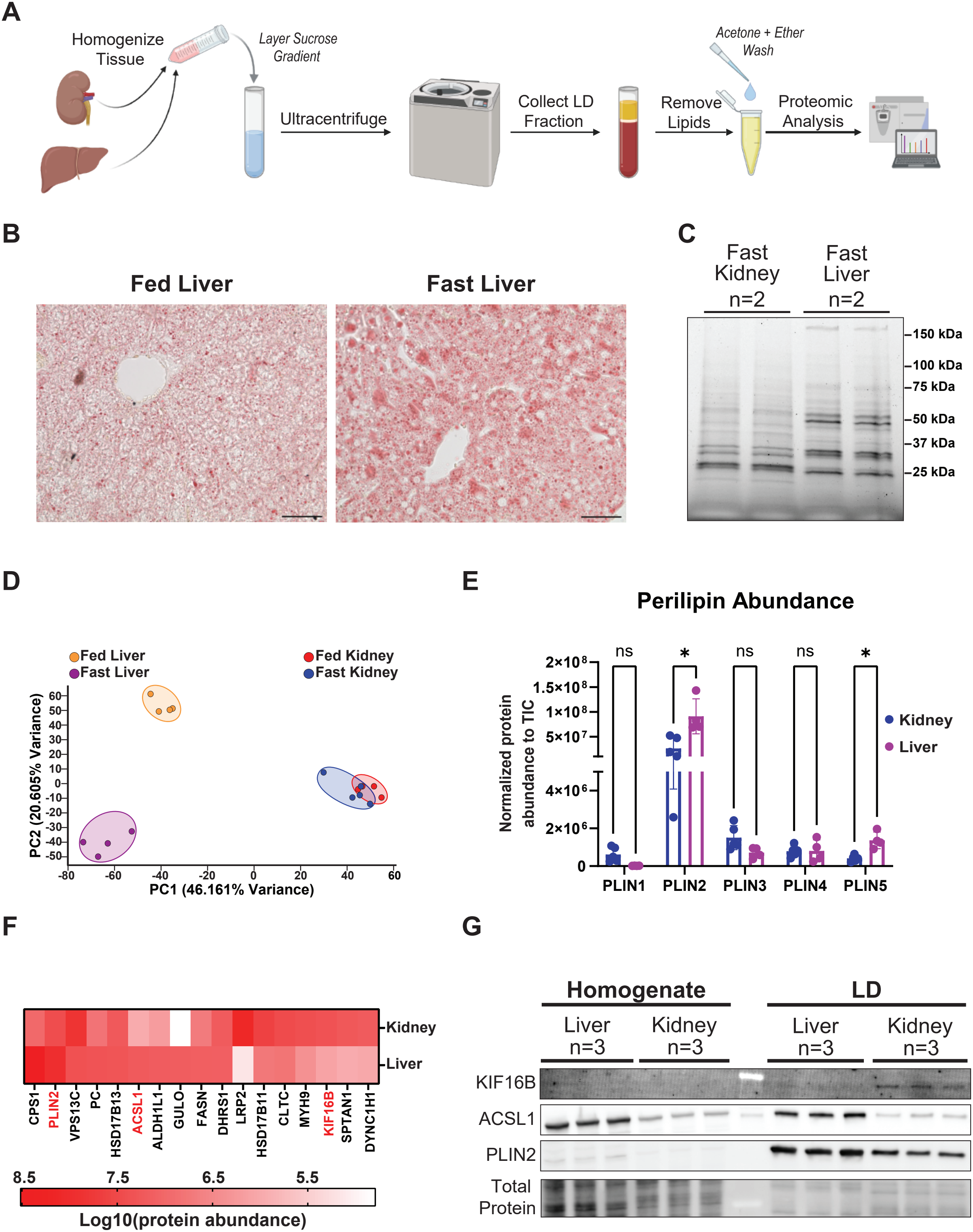
The kidney LD proteome diverges from the canonical liver LD proteome. **a.** Schematic of LD isolation protocol in kidney and liver tissue. **b**. Liver tissue stained with Oil-Red-O from either *ad-libitum* fed or 24h fasted mice. Scale bar represents 50 µm. **c**. Total protein of LDs isolated from kidney and liver tissue from 24-hour fasted mice detected via stain-free gel imaging. Fast liver, fast kidney n=2. **d**. Principal component analysis of isolated LD samples from fed and fast liver and kidney. Fed Liver n=4, Fast Liver n=4, Fed Kidney n=4; Fast Kidney n=5. **e**. Perilipin protein abundances normalized to total ion count (TIC) were compared directly between fast and IRI LD isolates. Fast Liver n=4, Fast Kidney n=5. **f**. Heat map of mean abundancies of top 10 LD proteins from fasted kidney and liver. Red text indicates representative proteins validated by western blot (Figure 3G). **g**. Whole tissue homogenate and isolated LD fractions in fasted liver and kidney samples were immunoblotted for KIF16B, ACSL1 and PLIN2. Fast liver, fast kidney n=3. Data expressed as Mean±SD, ∗P < 0.05, ns (not significant); multiple unpaired t-tests (e).

Similar to the kidney, LDs dramatically increase in the liver after a 24 hour fast (**Figure 3b**). Intriguingly, total protein imaging of SDS-PAGE separated LD lysates from the kidneys and livers of the same fasted mice revealed distinct banding patterns, suggesting the fasted kidney LD proteome differed from that of the liver (**Figure 3c**). As LD proteins have been previously described as key markers that distinguish LDs in different contexts^5,41,42,44^, we compared the LD proteome of fasted kidneys to the LD proteome of fasted livers. LDs were isolated from kidneys or livers of 24 hour fasted and *ad-libitum* fed mice. Isolated LD samples were subject to a thorough quality control check to ensure enrichment of canonical LD proteins, as well as de-enrichment of proteins marking other organelles such as mitochondria and the ER (**Figure S3a, b**). As an additional quality control, any experimental samples with no detectable PLIN2, a canonical LD protein, in the LD fraction were not submitted for subsequent LC-MS/MS proteomic analysis (**Figure S3b**).

We validated our proteomic technique and analysis by comparing our liver LD proteome against publicly available databases. To do this, we used an unbiased public database screen to identify similarities between the proteins detected in our liver LD proteome (**Table S1**) and those reported in publicly accessible databases (**Figure S3c**). We found that the highest similarity in protein targets between our data and previously characterized data was from the 2018 study by Kramer et al^45^, which also characterized proteins from LDs of fasted livers (**Figure S3c**).

We next compared the proteome of isolated liver LDs with that of kidney LDs during fasting. In agreement with total protein comparisons (**Figure 3c**), proteomic analysis showed heterogeneity between kidney and liver LD proteins (**Figure 3d**). A comparison of different protein signatures (**Figures S3d-e**) showed proteins of differential cellular function and biological processes between liver and kidney. For example, the kidney LD proteome was enriched for processes such as endocytosis and autophagy, which were not prominent pathways in the fasted liver LDs. In contrast, the hepatic LDs showed an enrichment of protein secretion and ER-Golgi transport proteins. Both the fasted liver and kidney LD proteomes confirmed an enrichment of lipid metabolic processes. We also observed that the known LD proteins, PLINs 1-5, were present in fasting liver and kidney LDs, with PLIN2 being the most abundant perilipin in both fasting liver and kidney LDs (**Figures 3e**). Subsequent analysis of the top 10 most abundant LD proteins from fasted kidney and liver identified numerous proteins differentially enriched or de-enriched in the kidney LD samples compared to liver LDs (**Figure 3f, g**).

To validate the proteomics data, we next immunoblotted for a subset of proteins displaying similar or divergent abundances between the kidney and liver LDs. As shown previously, immunoblotting confirmed that PLIN2 was common and similar in abundance in both kidney and liver fasting-induced LDs (**Figure 3g**). In contrast, Kinesin family member 16B (KIF16B), a plus-ended microtubule motor protein that has been described as a high-confidence LD associated protein in other studies^5^, was specifically detected on kidney LDs. Furthermore, Acyl-CoA Synthetase Long-chain 1 (ACSL1), a lipogenesis factor, was enriched on liver LDs as expected from proteomics (**Figure 3g**). Altogether, we find that during fasting, kidney LDs share many of the canonical LD proteins observed in liver-derived LDs, but also comprise of unique proteins, underscoring tissue specificity of the LD proteome.

### Kidney IRI and fast LDs display unique proteomes

We next investigated how the kidney LD proteome may remodel in response to different stimuli. To this end, we isolated LD fractions from 24 hour fasting or IRI-induced kidneys and conducted LC-MS/MS proteomics on samples after quality control assessment (see Methods) (**Figure S4a**). Since *ad-libitum* fed and uninjured sham kidneys have minimal LDs, we included only proteins that displayed a two-fold change or higher in the fast LDs compared to the fed LD fraction. Then, the mean abundances of the fed proteins were subtracted from the fasting protein abundances. We repeated this analysis for IRI conditions relative to sham (**Table S1-2**).

Principle component (PC) analysis indicated that kidney LD proteins in both stress conditions (Fasting and IRI) clustered together and away from the unstressed controls (Fed and Sham), consistent with proteome changes related to LD accumulation (**Figure 4a**). Notably, 30% of the highly abundant proteins in these kidney LD isolations were identified as previously described LD-localized proteins based on the Database for Annotation, Visualization, and Integrated Discovery (DAVID) tool, confirming significant LD enrichment (**Figure 4b**). When comparing the two datasets, we identified a core set of kidney LD proteins which were highly abundant in both conditions, such as PLIN2 and VPS13c. However, many proteins were unique to each stress condition such as PLIN4 which was only enriched on IRI LDs, while HSD17B11 was only enriched on fasted LDs. In line with this, GO term pathway analysis of the LD proteome in fast and IRI showed both common and distinct pathways (**Figure S4b-d**). Interestingly, even within the common pathways, different proteins emerged between the kidney fast and kidney IRI enriched LD proteome (**Figure S4d**). For example, although both stimuli displayed the GO term ‘fatty acid metabolism’, IRI samples exhibited a greater representation of proteins associated with fatty acid elongation, including HACD2, HACD3, and TECR suggesting the kidney LD proteome is differentially shaped by specific stressors.

**Figure 4:**
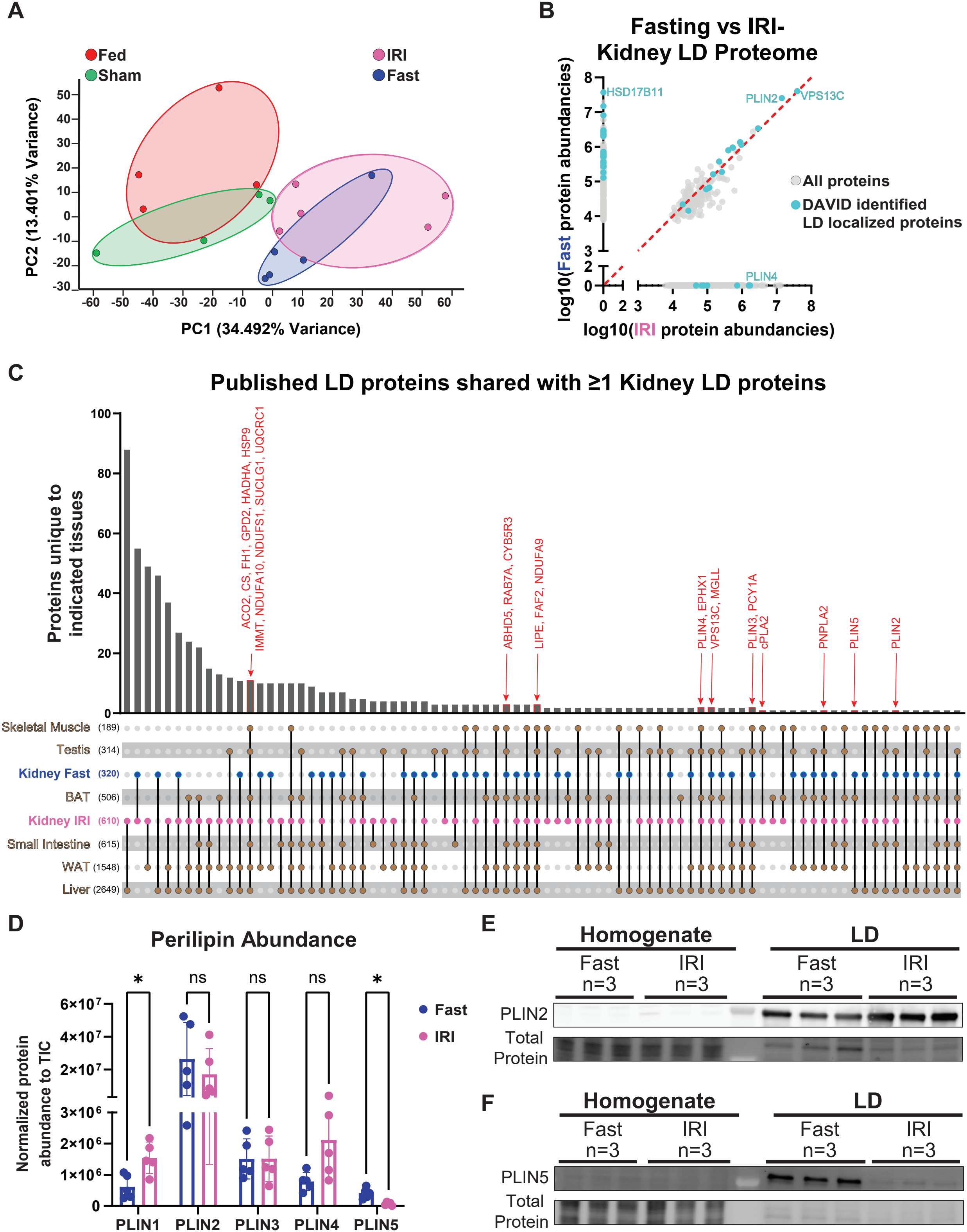
IRI and fast LDs display unique proteomes. **a.** Principal component analysis of isolated LD samples from fasted and IRI kidneys as well as their respective controls. Fed Kidney, Sham Kidney n=4; Fast Kidney, IRI Kidney n=5. **b**. Mean background-subtracted abundancies of proteins between kidney fast and IRI LD isolates. Cyan dots indicate proteins identified as LD localizing proteins based on DAVID KW pathway analysis. Red dotted line indicates X=Y line. **c**. UpSet plot showing proteins shared between kidney and multiple published mouse tissue databases. Circles highlighted in brown indicates proteins from published databases. Circles highlighted in blue and pink indicates LD proteome from the present study. Bars indicate the number of proteins detected exclusively in the tissue combinations shown by the connected dots. Text highlighted in red indicates LD proteins from select comparisons. **d**. Perilipin protein abundances normalized to TIC were compared directly between fast and IRI LD isolates. Fast Kidney, IRI Kidney n=5. **e**. Whole tissue homogenate and isolated LD fractions in fasted and IRI stressed kidney samples were immunoblotted for PLIN2. Fast kidney, IRI kidney n=3. **f**. Whole tissue homogenate and isolated LD fractions in fasted and IRI stressed kidney samples were immunoblotted for PLIN5. Fast kidney, IRI kidney n=3. **D**ata expressed as Mean±SD, ∗P < 0.05, ns (not significant); multiple unpaired t-tests (D).

Given the unique organ-specific and context-specific LD proteomic signatures, we next compared the enriched kidney LD protein dataset to published LD proteomes across multiple murine tissues and conditions. Briefly, high confidence LD proteome studies were curated from literature and compared to our proteomics datasets using a combined comparison method (see Methods for details). By comparing proteomes across these samples, the degree of similarity between proteomes can be assessed. Of note, kidney IRI LDs shared more unique proteins with liver LDs than fasting kidney LDs (**Figure 4c, Table S3**). The proteins shared between kidney fasting and published resources of other tissues (but not present in IRI) included proteins associated with LD homeostasis and intracellular trafficking (ABHD5, RAB7A). In contrast, there were more proteins shared between kidney IRI and published resources of other tissues (but not present in fasting), however these tended to be primarily associated with mitochondrial energy metabolism and oxidative phosphorylation (ACO2, CS, FH1, GPD2, HADHA, HSP9, IMMT, NDUFA10, NDUFS1, SUCLG1, UQCRC1). Of note, only 3 proteins were present in all tissue types analyzed (FAF2, LIPE, NDUFA9). Collectively, these comparisons highlighted the pronounced variation of LD proteomes across a wide variety of tissues and can be used as a resource to study the spectrum of LD protein characteristics across tissues.

### Kidney fasting induced LDs are enriched with PLIN5 and display increased LD-mitochondrial contact sites compared to IRI stimulated LDs

To further dissect how kidney LDs may be functionally distinct between fasting and IRI stimuli, we examined the abundances of the five mammalian PLIN proteins in each LD population by proteomics. Similar to the liver fasting LD perilipin composition (**Figure 3e**), PLIN2 was the most abundant perilipin in both kidney fast and kidney IRI LDs (**Figure 4d, e**). Notably, whereas PLIN1 was more abundant in the IRI LDs, PLIN5 was significantly more abundant in the fasting LDs (**Figure 4d, f**). We confirmed by immunoblotting that PLIN5 was substantially enriched in fasting LDs, whereas PLIN2 was present at similar levels in both IRI and fasting LDs (**Figure 4e, f**).

Since PLIN5 is thought to act as a tether which facilitates LD-mitochondrial contact sites^12,46–48^, we examined the contact sites of mitochondria and LDs by TEM. To distinguish mitochondria that are near LDs from specific LD-mitochondrial contact sites, a contact site was defined as direct physical interaction or wrapping between the two organelles (**Figure 5a-d**). Consistent with quantification by ORO staining (**Figure 2c**), TEM quantification also revealed more LDs in IRI kidney tissue (**Figure 5e**). Despite having less LDs, fasted kidney tissue had significantly more mitochondrial-LD contact sites (**Figures 5a, f**) than LDs in IRI kidney tissue. While the majority of LD-mitochondrial contact sites consisted of a single contact between one mitochondrion and one LD, LDs with 3+ mitochondrial contacts were more common in fasted kidney tissue (**Figure 5g**). As LD-mitochondrial contact sites are hypothesized to regulate fatty acid oxidation (FAO) in the cell^3,11,12,49^, we assessed FAO in mitochondria isolated from fasted and IRI kidneys. To isolate mitochondria specifically from the proximal tubular cells in which the LDs accumulate (**Figure 2g**) we utilized the *Ggt1-Cre;MITO-Tag* mouse^50^. Consistent with prior literature^50^, FAO capacity increased in proximal tubular mitochondria during fasting compared to the fed state (**Figure 5h**). In contrast, proximal tubular mitochondrial FAO capacity decreased after IRI (**Figure 5i**), likely reflecting cellular injury and mitochondrial dysfunction. These data further highlight the heterogeneity of LD-mitochondria associations and bioenergetic profiles in response to distinct stimuli. Collectively, the data indicate that fasting induced kidney LDs are enriched with PLIN5 and form more extensive LD-mitochondrial contacts. Consistent with these findings, fasting increased mitochondrial FAO capacity, while IRI suppressed this in proximal tubular tissue. Neither fasting nor IRI resulted in significant changes in overall spare respiratory capacity ratio, respiratory control ratio, or maximal respiratory capacity (**Figure S5a-h**), suggesting a primary effect on FAO capacity rather than overt impairment of mitochondrial respiration.

**Figure 5:**
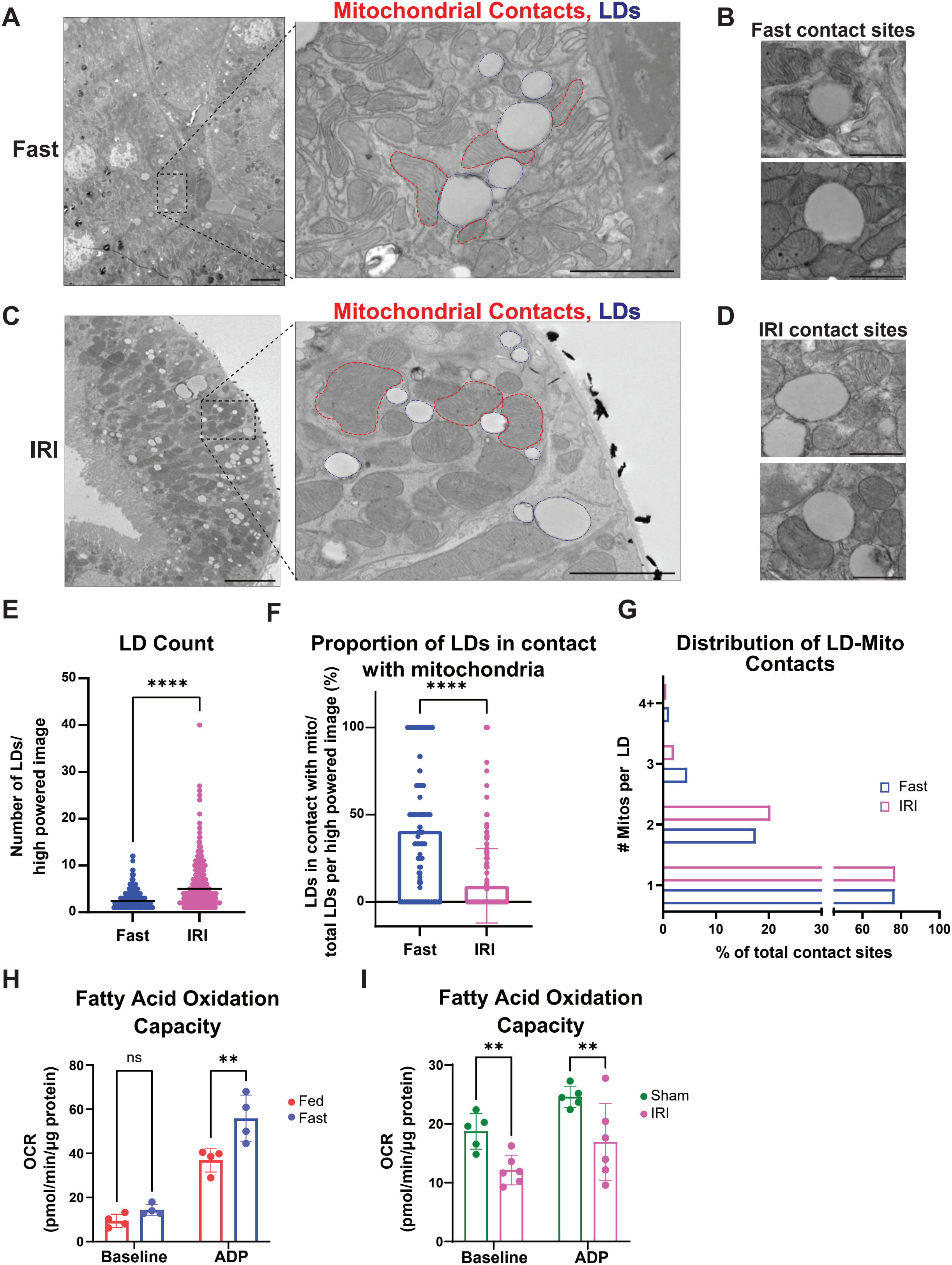
Fast LDs show an increase in LD-mitochondrial contact sites. **a, c.** Representative transmission electron microscopy (TEM) image of a tubule from (a) fasted or (b) IRI kidney tissue. Scale bar= 5 μm. Insets represent high magnification image of kidney tissue from fasted or IRI kidney tissue. Red dotted line represents mitochondria in contact with LDs; blue dotted line represents LD. Scale bar= 2 μm. **b, d.** TEM images of representative LDs in contact with mitochondria in (b) fast or (d) IRI Scale bar = 500 nm. **e**. Number of LDs per high powered image in fast and IRI quantified. Black bar indicates mean value. Images quantified: Fast, n= 253; IRI, n=377. **f**. Proportion of LDs in contact with mitochondria. Images quantified: Fast, n=253; IRI, n=377. **g**. Distribution of LD-mitochondrial contact sites in fasted and IRI kidney tissue. Fasted contact sites, n=713; IRI contact sites n= 482. **h**. Fatty acid oxidation capacity measured by oxygen consumption rate (OCR) using 40 μM palmitoyl-CoA as a substrate with proximal tubular mitochondria isolated from kidneys of fed or fasted mice. Fed, fast n=4. **i**. Fatty acid oxidation capacity measured by OCR using 40 μM palmitoyl-CoA as a substrate on proximal tubular mitochondria isolated from sham or IRI kidneys. Sham n=5; IRI n=6. Data expressed as Mean±SD, ∗∗∗∗ P<0.0001, ∗∗ P<0.01, ns (not significant); two-sided, unpaired t test (E, F), two-way ANOVA with Sidak’s multiple comparisons test (H-I).

### IRI LDs show preference for phospholipid polyunsaturated fatty acid turnover

Given the potential role for fasting induced LDs to affect mitochondrial bioenergetics, we hypothesized that proteomics may indicate other specialized roles for IRI-stimulated LDs. In support of this, GO term pathway analysis detected an enrichment of ‘phospholipid metabolism’ and ‘phospholipid biosynthesis’ enzymes in the IRI stimulated LDs, which were not present in fasting LDs (**Figure 6a, b**). Further analysis revealed that these categories included six enzymes (cPLA2, ACSL4, AGPAT3, LPCAT3, LCLAT1, and MBOAT7) associated with phospholipid turnover and were detected as significantly enriched in IRI stimulated LDs versus fasting LDs (**Figure 6c**). Notably, these enzymes can act on several polyunsaturated fatty acids (PUFAs), including arachidonic acid (AA) and its precursor, linoleic acid (LA)^51–54^. To validate the enrichment of this pathway, we immunoblotted for one of these enriched enzymes, PLA2G4A (denoted here as cPLA2), which had the most robust enrichment on IRI LDs, and had a commercially available antibody amenable for immunoblotting. Strikingly, immunoblots confirmed the enrichment of cPLA2 in the kidney IRI stimulated LDs (**Figure 6d**). From this, we next hypothesized that IRI stimulated LDs may be functionally connected to PUFA lipid metabolism and thus may display distinct PUFA lipid profiles compared to fasting induced LDs.

**Figure 6:**
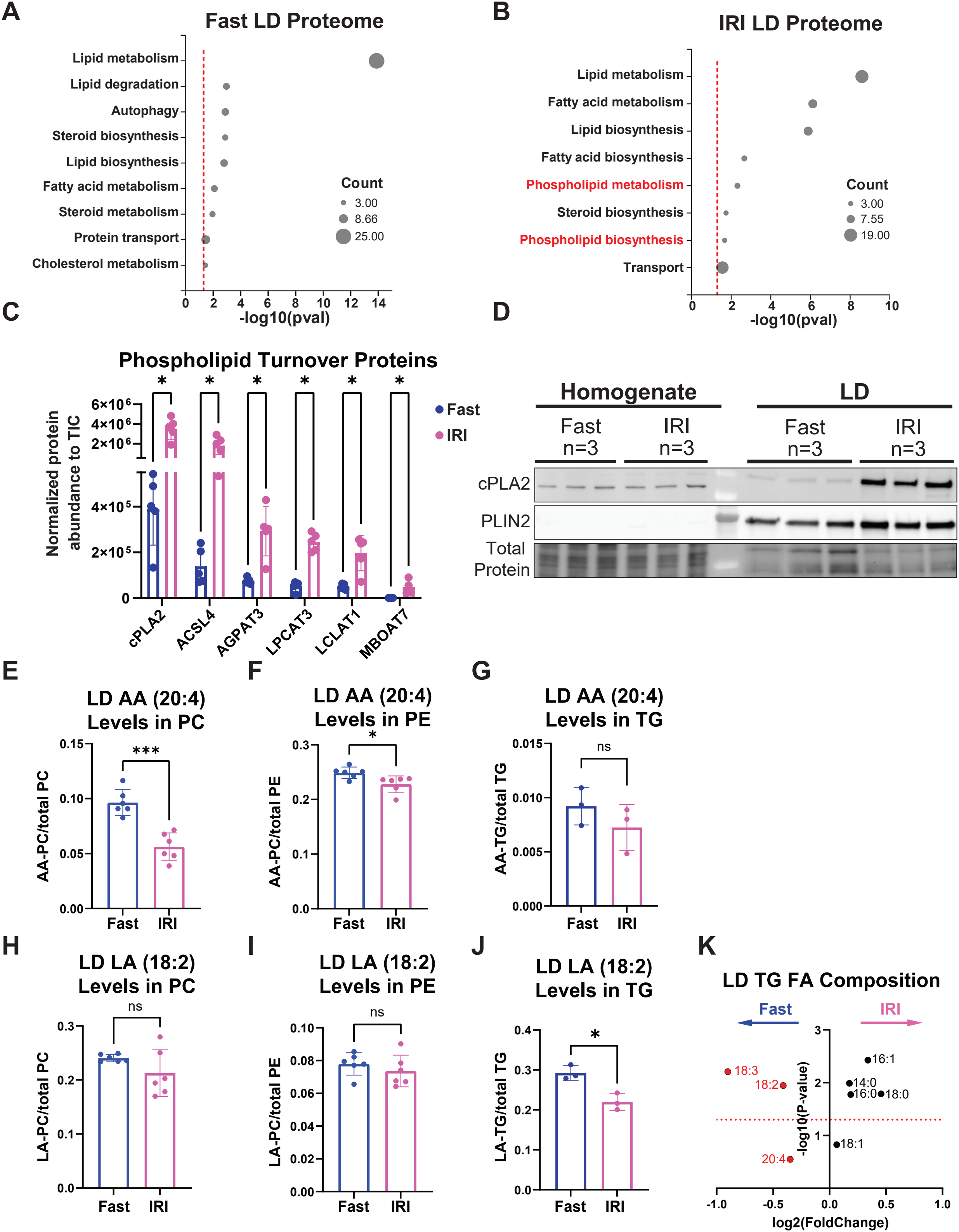
IRI LDs show preference for phospholipid polyunsaturated fatty acid turnover. **a-b.** Abbreviated Gene Ontology (GO) term pathways from LD proteins in (a) fasting or (b) IRI. Pathways colored in red indicate IRI specific pathways. **c**. Phospholipid turnover protein abundances normalized to TIC were compared directly between fast and IRI LD isolates. Fast Kidney, IRI Kidney n=5. **d**. Whole tissue homogenate and isolated LD fractions in fasted and IRI stressed kidney samples were immunoblotted for cPLA2 and PLIN2. Fast kidney, IRI kidney n=3. **e, h.** Either (e) AA or (h) LA containing PC levels were compared between fasting and IRI from isolated LDs. Fast Kidney, IRI Kidney n=6. **f, i.** Either (f) AA or (i) LA containing PE levels were compared between fasting and IRI from isolated LDs. Fast Kidney, IRI Kidney n=6 **g, j.** Either (g) AA or (j) LA containing TG levels were compared between fasting and IRI from isolated LDs. Fast Kidney, IRI Kidney n=3 **k.** Volcano plot showing TG lipidome of isolated LDs in IRI and fast. Points at right side of plot are enriched in IRI; points at left side of plot are enriched in fast. Red dotted line indicates p-value=0.05. Data expressed as Mean±SD, ∗P < 0.05, ∗∗P < 0.01, ∗∗∗P < 0.001, ns (not significant); one-tailed Fisher Exact Test (A-B), multiple unpaired t tests (C), two-sided, unpaired t test (E-J), multiple student’s t-test (K).

We next utilized liquid chromatography coupled with mass spectrometry (LC-MS) lipidomics to profile LDs generated from IRI or fasting conditions. Consistent with their enrichment of LA and AA mobilizing enzymes, IRI stimulated LDs displayed significantly decreased amounts of AA in the predominant LD phospholipids phosphatidylcholine (PC) and phosphatidylethanolamine (PE)^55–57^, (**Figure 6e-f, Figure S6a-b**). We also examined LA containing phospholipids, from IRI stimulated LDs, finding that LA-containing PC and PE did not have significant differences between fasting and IRI, though there was a mild downward trend in IRI LDs for LA containing PC and PE (**Figure 6h-i**). We next examined whether the differences in LD associated AA-containing phospholipids reflected changes in overall kidney cortex phospholipids. Comparison of whole-tissue phospholipid levels revealed no substantial differences in overall AA-containing phospholipid abundance during fasting, but a decrease in AA containing PC in IRI compared to Sham. (**Figure S6c-d**).

We also examined the AA and LA contents of LD TG pools. Similar to the PC and PE AA phospholipids, TG analysis revealed a lower abundance of PUFA containing TGs in IRI derived LDs compared with fasting derived LDs. This difference was primarily driven by a reduction in LA containing species and α-linolenic acid (18:3) containing TG species (**Figure 6j-k, Figure S5e**). IRI LD TG also exhibited decreased levels of LA, and a slight dampening of AA that was below statistical significance (**Figure 6g, j, k**). Instead, IRI LD TGs were enriched in saturated or monounsaturated acyl chains (**Figure 6k**). Collectively, this indicates that the IRI LD lipidome displays significant acyl chain saturation distinctions compared to fasting LDs. We speculate this may correlate with PUFA acyl chain mobilization to fuel signaling lipids for post-IRI inflammatory signaling or repair and will be the subject of future studies.

## Discussion

LDs have been observed in the kidney in response to stimuli such as fasting or injury, but a persistent question is whether these LDs perform unique functions in these contexts. Here, we shed light on this question by providing a comprehensive analysis of the proteomes, lipidomes, and spatial distributions of kidney LDs in these distinct conditions. We show that in response to two different stimuli, 24-hour fasting or ischemia reperfusion injury (IRI), the kidney accumulates distinct LD populations that differ in both protein and lipid profiles. Although both stimuli promote renal LD accumulation, they represent fundamentally different physiological environments. IRI is characterized by an interruption of renal blood flow followed by reperfusion, resulting in oxidative stress, inflammation, and cellular injury^40^. In contrast, fasting elicits systemic metabolic adaptations characterized by increased adipose tissue lipolysis and elevated circulating non-esterified fatty acids. These circulating fatty acids can subsequently be taken up by peripheral tissues, including the kidney, and incorporated into LDs^33^. Thus, while IRI represents an injury-associated stimulus, fasting provides a distinct metabolic context in which renal LD accumulation occurs without an ischemic insult. Collectively, our data reveal distinct signatures of LDs formed from both fasting and IRI that correlate with these conditions. As discussed further below, they indicate that fasting stimulates the accumulation of PLIN5-positive LDs that display increased associations with mitochondria, consistent with their role in kidney FAO bioenergetics. In contrast, IRI LDs do not contain abundant PLIN5. Instead, our proteomics reveals an enrichment of PUFA-metabolizing enzymes including cPLA2 that decorate IRI LDs. In line with this, IRI LDs exhibit reduced PUFA-acyl chain lipids compared to fasting LDs. The observation that both stimuli promote LD accumulation is intriguing given that the kidney is not typically considered a major lipid storage tissue, and LDs are sparse under basal conditions. This raised the question of whether renal LD accumulation represents a common, shared response to both stimuli or whether the underlying stimulus determines the molecular composition and functional properties of the resulting LD populations in the kidney, like what is shown in other tissues^9,58–61^.

By comparing IRI and fasting induced LDs, we distinguished kidney LD features associated with bioenergetic homeostasis (such as PLIN5), separate from those associated with an injury state (such as cPLA2). Understanding these distinctions could provide insight into the potential roles of LDs during kidney injury and help identify molecular features that distinguish injury-specific LD populations. An important consideration in this approach, however, is that fasting itself induces extensive metabolic remodeling, including changes in fatty acid availability, substrate utilization, mitochondrial metabolism, and autophagic activity^62^. Therefore, differences observed between the two conditions may reflect not only injury-associated processes but also the distinct systemic and cellular metabolic adaptations that occur during fasting. Nevertheless, this comparison provides an opportunity to examine how the kidney organizes and utilizes LDs in response to fundamentally different biological demands.

Here we show that IRI LDs are larger and more morphologically heterogeneous and span the entire tubule in the corticomedullary junction (CMJ) as opposed to the fasting LDs which are more uniform and localize to the basolateral surface of the tubule throughout the kidney cortex. Smaller LDs are thought to be more dynamic in nature with high turnover rates, while larger LDs are thought to primarily serve as reserves for neutral lipids^9,63^. It has also been shown that in tissues such as *Drosophila* fat body, differential spatial populations are maintained, with smaller LDs, adjacent to the cell surface facing the blood. These LDs actively respond to changes in organismal nutrient status and are thought to be derived from circulating lipid sources. Larger LDs from the same tissue are thought to be sourced from de novo lipogenesis within the fat body^64^. Consistent with the current model of LD accumulation in fasting kidney^33^, the LD accumulation size and spatial orientation may suggest that the smaller, basolateral oriented LDs in fasting kidney may be derived from circulating lipids and more dynamic in nature while in IRI kidneys the CMJ LDs may be derived from de novo lipogenesis.

The CMJ region where LDs accumulate in IRI is susceptible to injury due to its hypoxic environment, a consequence of limited regional blood supply and the high metabolic demands of tubular epithelial cells^37,40^. Additionally, the unique architecture of the renal medullary microcirculation predisposes this region to vascular congestion during ischemia, exacerbating local hypoxia following reperfusion^37,40^. Beyond this regional accumulation of LDs in the IRI condition, we also found that LDs predominantly accumulate within proximal tubular cells, in contrast to other kidney injury conditions such as Alport syndrome and diabetic kidney disease where LDs have been shown to accumulate within the glomeruli^24,29,65^. The proximal tubule is one of the most metabolically active regions of the kidney, relying heavily on mitochondrial fatty acid oxidation (FAO) to generate energy^23^. However, this dependence on oxidative metabolism also makes proximal tubular cells particularly vulnerable to conditions that compromise mitochondrial function, such as ischemia and reperfusion. In fact, mitochondrial FAO capacity is impaired after IRI and could be contributing to LD accumulation. There is also the possibility that the esterification and sequestration of fatty acids into LDs could represent an adaptive mechanism to limit the accumulation of potentially lipotoxic lipid species in the cytosol. Altogether, the enrichment of LDs in IRI shows a correlation of LD accumulation in regions and cell types with heightened injury susceptibility which may be indicative of LD accumulation as a response to kidney injury.

The accumulation of LDs within proximal tubular cells was not exclusive to IRI conditions, as we also observed LD accumulation in the proximal tubule during fasting, however the underlying mechanism for LD formation appears to be fundamentally different. In contrast to IRI, there is an increase in mitochondrial FAO during fasting. Studies have shown that LD accumulation during fasting may result in part from increased autophagy resulting in an increase in free fatty acid levels from organelle breakdown^66,67^. Additionally, the accumulation of LDs in a fasted state is proposed to arise from an increase in free fatty acid uptake derived from circulation^33^. Rather than reflecting impaired mitochondrial function, fasting associated LD accumulation may represent an adaptive mechanism for storing and mobilizing fatty acids in a controlled manner to support the energetic requirements of proximal tubular cells.

While both fasting and IRI stimulated LDs are decorated with PLIN2, a more ‘universal’ perilipin, LDs from fasted kidneys were enriched in PLIN5, a protein previously implicated in mediating LD–mitochondrial interactions and facilitating fatty acid trafficking from LDs to mitochondria for subsequent β-oxidation^12,68^. Consistent with this role, we observed increased LD-mitochondrial contact sites and enhanced mitochondrial FAO capacity in proximal tubular cells during fasting. Together, these observations support the possibility that fasting induced LDs participate in the controlled storage and mobilization of fatty acids to support mitochondrial energy metabolism. A limitation of this study is that the FAO capacity measurements do not differentiate whether mitochondrial FAO is specifically elevated in mitochondria physically associated with LDs compared with mitochondria that are not in contact with LDs. Thus, we cannot directly determine whether the increased LD–mitochondrial interactions facilitate localized fatty acid transfer and oxidation. Future studies that measure FAO in LD-associated compared to non-associated mitochondria will be crucial to determining the functional significance of these contact sites in the context of cell metabolism.

In contrast, LDs generated during IRI were enriched in several proteins associated with PUFA processing, including cPLA2G4A (cPLA2). Of particular interest, cPLA2 has previously been shown to localize to LDs in inflammatory cells, where LDs have been implicated in eicosanoid synthesis by regulating polyunsaturated fatty acid (PUFA) availability such as arachidonic acid (AA) and linoleic acid (LA)^69,70^. Indeed, AA has been shown to be incorporated into TGs within the neutral lipid core of LDs^71,72^. More recently, studies in inflammatory macrophages demonstrated that LDs can serve as reservoirs of AA that can be mobilized for PGE2 synthesis through coordinated interactions between LDs and other organelles^73–75^. The kidney has been shown to have high levels of PUFA containing lipids including AA^76,77^, and importantly, prostaglandins such as PGE2 and prostacyclin (PGI2) have also been shown to exert renoprotective effects during renal IRI^28,78–81^. Taken together, this suggests that LD associated PUFA turnover may contribute to the production of bioactive lipid mediators involved in certain protective signaling pathways.

Beyond its role in releasing AA for eicosanoid synthesis, cPLA2 has also been implicated in LD biogenesis through mechanisms independent of AA release and neutral lipid synthesis. Specifically, cPLA2-mediated hydrolysis of phospholipids (PLs) has been proposed to regulate the relative abundance of lysophospholipids and phospholipids within the phospholipid monolayer of nascent LDs, thereby facilitating the positive membrane curvature required for LD formation and expansion^71,82,83^. Intriguingly, we only observe cPLA2 on the droplet fraction in IRI kidneys but not fasted kidneys, suggesting differential mechanisms of LD formation.

In addition to the differences observed in LD phospholipids, we also noted reduced abundance of LA containing TG species in the neutral lipid core of LDs during IRI relative to fasting. One possibility is that these LA lipids may undergo increased lipid peroxidation during IRI, resulting in more oxidized LA lipid species in the neutral lipid core. During IRI these oxidized lipids may be sequestered within LDs rather than allowing their accumulation in other cellular lipid pools^20,22,30^. Another possibility is that the relative enrichment of LA containing TGs during fasting reflects preferential utilization of more saturated fatty acids for mitochondrial FAO, leaving a greater proportion of PUFAs stored within LDs. In cultured astrocytes, it has been shown that saturated or monosaturated fatty acids are preferred FAO substrates over polyunsaturated fatty acids^84^. Finally, the increased availability and renal uptake of circulating PUFAs during fasting may also be contributing to the greater accumulation of PUFA containing TG species. However, an important limitation of this study is that the LDs were isolated from the whole kidney as opposed to separating out the cortex and CMJ LDs due to feasibility. Therefore, we cannot determine whether the molecular differences observed between conditions are uniform across the kidney or whether distinct spatial regions have distinct LD sub populations with unique lipid and protein signatures. Future studies incorporating region specific LD isolation will be important for establishing the relationship between the spatial distribution of renal LDs and their molecular composition.

Our broad comparative analysis of LD enriched fractions across multiple murine tissues and experimental contexts highlights the remarkable tissue and context specificity of the LD proteome *in vivo*. Of note, from our fasted kidney and liver LD proteome comparisons we saw that fasted kidney LD proteome enriched for processes such as endocytosis and autophagy, which were not prominent pathways in the fasted liver LDs, suggesting potentially more involvement of autophagy related processes in kidney LDs compared to hepatic LDs during fasting. On the other hand, in hepatic LDs we observed an enrichment of protein secretion and ER-Golgi transport proteins which may reflect the liver’s role in secretion of lipids to periphery tissues. Our UpSet plot showed that although perilipins (PLINs) are well established LD coat proteins, individual family members exhibit distinct tissue distributions. Intriguingly, we found that PLIN family members were not the most consistently detected proteins across all tissue LD populations. Instead, we see that FAF2, LIPE and NDUFA9 were conserved LD proteins across all analyzed tissues and conditions (**Figure 4C**). This multi-tissue LD analysis not only underscores the striking heterogeneity of LD proteome but also serves as a valuable resource for mapping tissue and context-specific LD protein landscapes and can be used for future research into the molecular underpinnings of tissue specific LD biology. One limitation of our multi-tissue analysis is that we did not distinguish between different stress conditions within each tissue type, as LD accumulation occurs under different stress conditions across tissues. Consequently, our analysis may not fully capture stress-specific responses within individual tissues.

Our multi-tissue LD analysis also exposes important inconsistencies across published datasets, which point to clear opportunities for improving how LD proteomes are defined. Notably, criteria used to distinguish bona fide LD-associated proteins from proteins that co-purify during LD isolation varied across studies. Establishing more consistent classification criteria and incorporating quantitative enrichment over appropriate controls will be important for improving signal to noise and will facilitate meaningful comparisons across studies when analyzing large scale proteomic datasets. Interestingly, among the LD proteome shared between kidney IRI, skeletal muscle, liver, white adipose tissue, brown adipose tissue, small intestine and testis all of the proteins (ACO2, CS, FH1, GPD2, HADHA, HSP9, IMMT, NDUFA10, NDUFS1, SUCLG1, UQCRC1) are mitochondrial proteins (**Figure 4C**), with some of these proteins being mitochondrial matrix or inner mitochondrial membrane proteins. Given the dynamic interactions between LDs and other organelles, including the endoplasmic reticulum, mitochondria, and peroxisomes, proteins identified in LD enriched fractions may not reflect genuine LD proteins. However, proteomics alone is not sufficient to definitively distinguish bona fide LD associated proteins from proteins that may have co-isolated during LD purification. Additional approaches are necessary to establish LD localization.

Overall, our data indicate context dependent differences in the spatial distribution, morphology, molecular composition, and organelle associations of LDs in fasting and IRI. We found that IRI induced LDs are larger and concentrated in the corticomedullary junction, a more injury susceptible region within the kidneys, with a PUFA turnover signature, whereas fasting is associated with smaller LDs which are dispersed throughout the kidney cortex with a stronger LD–mitochondrial association. Together, we characterize renal LDs as dynamic, context-specific organelles rather than a single uniform storage compartment (**Figure 7**).

**Figure 7:**
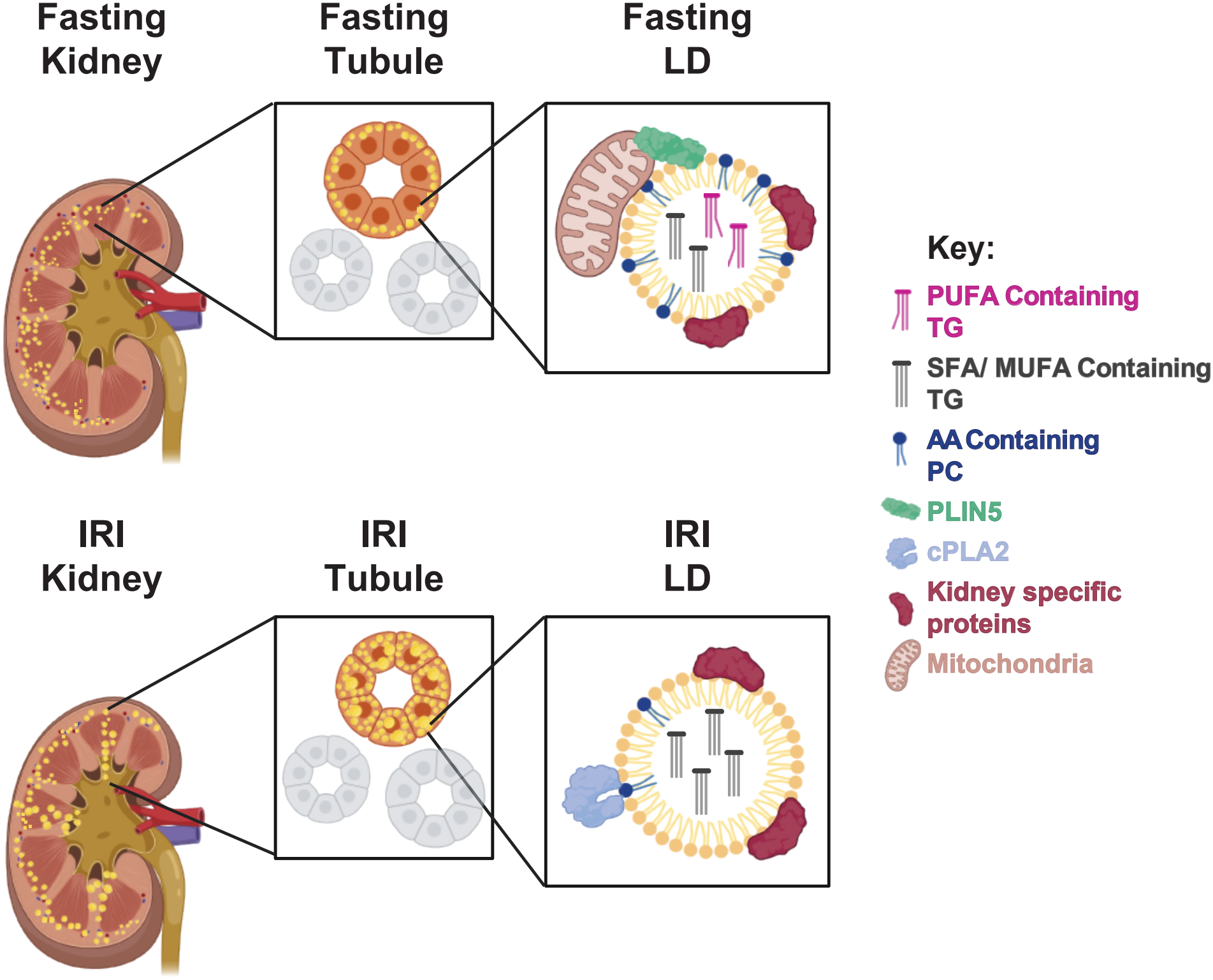
Stimuli-specific kidney LD signatures. Graphical summary of distinct LD signatures in fasting (top) and IRI (bottom) **Supplemental Figure Legends**

## Supporting information

Table S1-Liver and Kidney Proteomics Data Table

Table S2-Kidney Proteomics Background Subtraction

Table S3-Full upset plot dataset

## Figure Legends

***Supp Figure 1:* Lipid Droplets (LDs) accumulate in kidney tissue under distinct stress conditions.**

**a.** Simplified schematic of a cross section of renal tubule. Green represents apical side of tubule facing the lumen, magenta represents the basolateral side of tubule facing blood.

**b.** Cholesterol ester (CE) levels from whole kidney tissue across all conditions via LC-MS/MS.

**c-d.** Images taken of thin layer chromatography (TLC) plates to visualize CE, and TG between kidney tissue of fed and fast (c) or sham and IRI (d). CE and TG were visualized on the same plate.

**e.** Representative intercellular images of kidney tissue using transmission electron microscopy. LDs indicate lipid droplets in cells. Insets represent an individual LD. All scale bars represent 1 µm.

Data expressed as Mean±SD, ns (not significant); ordinary one-way ANOVA with Tukey’s multiple comparisons test (B).

***Supp Figure 2:* IRI and fasting result in differential LD morphology and spatial patterning in the kidneys.**

**a-b.** Representative cross sections of tubules with large LDs in lumen. White dotted line denotes basolateral edge of tubule. Green dotted line denotes apical surface of tubule. All scale bars represent 10 µm.

**c.** Number of LDs binned based on area.

**d.** Higher power images of single kidney tubule from both stimuli stained with Lotus Lectin (green), Oil-Red-O (magenta) and DAPI (blue). Scale bar represents 10 µm

***Supp Figure 3:* The kidney LD proteome diverges from the canonical liver LD proteome.**

**a.** Whole tissue homogenate and isolated LD fractions in fed and fasted liver samples were immunoblotted for PLIN2 (LD marker), Calnexin (endoplasmic reticulum marker) and VDAC (mitochondrial marker). Fast liver, fast kidney n=4.

**b.** Whole tissue homogenate and isolated LD fractions in fed and fasted kidney samples were immunoblotted for PLIN2 (LD marker), Calnexin (endoplasmic reticulum marker) and VDAC (mitochondrial marker). Red box indicated excluded sample with no detectable PLIN2. Fed kidney, fast kidney n=3.

**c.** Liver fed and fasted proteomics dataset compared to publicly available data.

**d-e.** Comprehensive protein signature analysis was performed on LD proteins in (c) fasted livers or (d) fasted kidneys. Green text indicates biological process pathways; magenta text indicates molecular function pathways of proteins. N = 22,696 mouse genes, n=input proteins

One-sided hypergeometric tail P (X ≥ k) (C-D)

***Supp Figure 4:* Kidney IRI and fast LDs display unique proteomes.**

**a.** Whole tissue homogenate and isolated LD fractions in IRI and sham kidney samples were immunoblotted for PLIN2 (LD marker), Calnexin (endoplasmic reticulum marker) and VDAC (mitochondrial marker). Sham kidney, IRI kidney n=3. N/A indicates no protein loaded in well (empty well).

**b-c.** GO term analysis of high confidence isolated LD proteins in (b) fasting or (c) IRI. Blue highlighted pathways are unique to fasting, magenta highlighted pathways are unique to IRI.

**d.** Shared GO term pathways between fasting and IRI. one-tailed Fisher Exact Test (B-C)

***Supp Figure 5:* Kidney Fasting induced LDs are enriched with PLIN5 and display increased LD-mitochondrial contact sites compared to IRI simulated LDs**

Oxygen consumption rate (OCR) was measured with 2.5 μg mitochondria per well with 40 μM Palmitoyl-CoA/0.5 mM Carnitine/1 mM Malate. Baseline (BL) measurements were taken for 6 minutes; followed by treatment with 4 mM adenosine diphosphate (ADP) and measurement for 3 minutes; followed by treatment with 2 μM Oligomycin (Oligo) and measurement for 5 minutes; followed by treatment with 2 μM CCCP and measurement for 3 minutes; followed by treatment with 2 μM Antimycin A (AA).

**a, e.** OCR in isolated proximal tubular mitochondria from (a) fed vs fast or (e) sham vs IRI kidneys. Fed, fast n=4. Sham n=5; IRI n=6.

**b, f.** Maximum respiratory capacity (b) fed vs fast or (f) sham vs IRI isolated proximal tubular mitochondria. Fed, fast n=4. Sham n=5; IRI n=6.

**c, g.** Spare capacity ratio (c) fed vs fast or (g) sham vs IRI isolated proximal tubular mitochondria. Fed, fast n=4. Sham n=5; IRI n=6.

**d, h.** Respiratory control ratio (d) fed vs fast or (h) sham vs IRI isolated proximal tubular mitochondria. Fed, fast n=4. Sham n=5; IRI n=6.

Data expressed as Mean±SD, ns (not significant); unpaired t test (B-D, F-H)

***Supp Figure 6:* IRI LDs show preference for phospholipid polyunsaturated fatty acid turnover.**

**a-b.** Volcano plot showing (a) PC or (b) PE lipidome of isolated LDs in IRI and fast. Points at right side of plot are enriched in IRI; points at left side of plot are enriched in fast. Red dotted line indicates p-value=0.05.

**c, d.** AA containing (c) PC levels or (d) PE levels were compared between fed vs fast and sham vs IRI from kidney cortex. Fed Kidney, Fast Kidney n=4; Sham kidney, IRI kidney n=3.

**e.** 18:3 containing TG levels were compared between fasting and IRI from isolated LDs. Fast Kidney, IRI Kidney n=3

Data expressed as Mean±SD, ∗P < 0.05, ns (not significant); multiple student’s t-test (A-B), ordinary one-way ANOVA with Tukey’s multiple comparisons test (C-D), two-sided, unpaired t test (E).

*Table S1-Liver and Kidney Proteomics Data Table*

### TIC normalized proteins sheet

Contains protein abundance values normalized to the total ion count (TIC) of each sample

*Table S2-Kidney Proteomics Background Subtraction Data Table*

### k FedvFast sheet, k ShamvIRI sheet

Includes proteins with at least a twofold increase in abundance under experimental conditions (Control/Experimental ≤ 0.5). Proteins with an average abundance of 0 in both conditions were excluded. Proteins with < 3 detected values were replaced with 0. The “Bckgrnd sub ave” column represents Experimental mean – Control mean.

*Table S3-Full upset plot dataset*

### Individual tissue sheets

Each sheet contains a compilation of all proteomics data from a specific tissue.

#### All comparisons sheet

Contains a TRUE/FALSE matrix indicating whether each protein has been previously identified in the LD fraction of each tissue type.

## Resource Availability

### Lead contact

Further information and requests for resources should be directed to the lead contact, Sarah C. Huen.

### Materials availability

All unique reagents generated in this study are available from the lead contact.

### Data and code availability

The mass spectrometry proteomics data have been deposited to the ProteomeXchange Consortium via the MassIVE repository with the dataset identifier PXT000691 and MassIVE identifier MSV000104315.

## Acknowledgments

The authors are grateful to Dr. Natalia Gunko, Ethan Ozment and Phoebe Doss in the UT Southwestern Electron Microscopy Core and their funding sources (NIH grant 1S10OD021685-01A1). We also thank Dr. Orson Moe and Jessica Peters for their assistance with plasma creatinine measurements. We thank Drs. Andy Lemoff and Joe Otto in the UT Southwestern Proteomics core. We acknowledge the following resources: the DAVID database^85,86^and Biorender. We thank Drs. Joel Goodman and Anju Sreelatha for their continued support and advice. This work was supported by R01DK126887 (W.M.H./S.C.H.), R35GM137984 (S.C.H.), R01DK135555 (S.C.H.), and R35GM119768 (W.M.H.) grants from the National Institutes of Health.

## Author Contributions

C.J. performed all cell biology and biochemical experiments, collected and submitted samples, conducted all analyses, and co-wrote the manuscript. J.G.Jr. quantified organelle contact sites, S.G. conducted literature review and comprehensive LD proteome analysis. I.N. and M.R. conducted seahorse respiratory capacity assays and analysis. M.S. assisted with proteomic analysis. A.V. assisted in project conceptualization. K.F., R.M., T.M. and J.B. assisted with mouse work. J.G.M. assisted in lipidomics analysis. G.D.d.V. conducted lipidomics analysis. S.C.H. and W.M.H. provided funding, provided conceptual mentorship, supervised the work, conducted analysis, and co-wrote the manuscript.

## Declaration of Interests

S.C.H. is a member of the scientific advisory board for Early Marker, Inc., unrelated to the present work.

## Declaration of AI-assisted Technologies in the Manuscript Preparation Process

During the preparation of this work, the authors used ChatGPT (OpenAI) to help develop a Python literature-search script to generate comprehensive LD proteome analysis as well as to improve the clarity, grammar and readability of the manuscript. After using this tool, the authors reviewed and edited the content as needed and take full responsibility for the content of the published article.

## Methods

### Mouse Handling

All animal experiments were performed in accordance with institutional regulations after protocol review and approval by Institutional Animal Care and Use Committees at the University of Texas Southwestern Medical Center. All experiments were conducted on 10-14 week old male C57BL/6J (Jackson, Strain #:000664) mouse strains which were maintained and housed under standard laboratory conditions with a 12-hour light:dark cycle. Mice were provided ad libitum access to water and standard chow (Harlan Teklad, 2916), except when noted by specific experimental protocols.

### Mouse Models

Ad libitum–fed male 10-14-week-old mice were anesthetized with ketamine/xylazine and subjected to ischemia/reperfusion injury (IRI). Mice were subjected to bilateral renal IRI unless otherwise noted. The right kidney pedicle and then the left kidney pedicle was clamped for 30 minutes using a nontraumatic vascular clamp (Fine Science, 18055-05) for IRI or not clamped for sham controls. Postoperatively, mice were returned to the cage with ad libitum access to chow pellets in the hopper as well as moist chow on the cage floor. For fasting experiments, mice were fasted for 24 hours. All tissues were collected 24 hours post respective stress.

### Tissue Histology

For histologic evaluation, tissues were fixed in 4% paraformaldehyde for 1 hour at 4°C, then sucrose dehydrated in 30% sucrose. To stain tissues for neutral lipids, tissues were embedded in optimal cutting temperature (OCT) compound and sectioned (6 μm). The tissues were then stained with Oil red O (ORO, Sigma Aldrich O0625) in isopropanol for 2-3 minutes and then rinsed under running deionized water. Stained sections were then mounted with aqua-poly mount media. ORO sections were then imaged with a Keyence microscope (BZX-800) using brightfield imaging. For immunostaining, frozen kidney tissues embedded in OCT were sectioned (6 μm) and permeabilized with 0.2% Tween-20 for 30 minutes. Tissues were then blocked in 5% normal donkey serum for 1 hour before incubating with primary antibodies overnight at 4°C. anti-PLIN2 (Proteintech 15294-1-AP) was used at a concentration of 1:100. Secondary antibodies were then incubated for 1 hour at room temperature. Anti-rabbit (Invitrogen A31573) was used at a concentration of 1:200. DAPI (Thermo Scientific 62248) was used at a concentration of 1:5000, lotus lectin (Vector Laboratories FL13212) was used at a concentration of 1:100. Images were taken with a Zeiss microscope (LSM780 with 2-P) or Keyence microscope (BZX-800) and processed in ImageJ. For electron microscopy, animals were perfused with 4% paraformaldehyde, 2.5% glutaraldehyde, and 0.2% picric acid in 0.1M phosphate buffer. Tissue was cut into 1 mm cubed pieces from either the cortex or corticomedullary junction region of the kidney and fixed with 2.5% (v/v) glutaraldehyde in 0.1M sodium cacodylate buffer. Samples were fixed in 4% paraformaldehyde, 2.5% glutaraldehyde, and 0.2% picric acid in 0.1M phosphate buffer. Further processing was performed by the UT Southwestern Electron Microscopy Core. Samples were rinsed with 0.1M phosphate buffer, then post-fixed for 1 hour with 1% osmium tetroxide and 1.5% potassium ferricyanide in 0.1M sodium cacodylate. They were then rinsed with water and incubated at 4°C overnight in an aqueous solution of 0.5% uranyl acetate and 25% methanol. The next day, samples were rinsed with water and incubated for 30 minutes at 60°C in lead L-aspartate. After another water rinse, they were dehydrated in a graded ethanol series (50%, 70%, 85%, 95% [x2], 100% [x4]) for 8 minutes in each step. Samples were transitioned to propylene oxide for 10 minutes, then infiltrated for 2 hours with a 2:1 mixture of propylene oxide and Epon resin. They were then left overnight in a 1:2 ratio of propylene oxide and Epon resin under vacuum. Samples were placed in pure Epon resin under vacuum twice for two hours each, then embedded in fresh Epon before being placed in a polymerization oven at 60°C for 48 hours. Polymerized blocks were manually trimmed with a razor blade, then sectioned with a diamond knife on a Leica Ultracut7 ultramicrotome and collected onto formvar-coated copper grids. Images were acquired with a JEM-1400 Plus transmission electron microscope equipped with a Tungsten source operated at 80 kV using an AMT-BioSprint 16M CCD camera.

### Tissue Lipidomics

All the solvents used were HPLC or LC/MS grade and purchased from Sigma-Aldrich (St Louis, MO, USA). Splash® Lipidomix® standards were purchased from Avanti (Alabaster, AL, USA). The lipid liquid-liquid extractions (LLE) were performed in 16×100mm glass tubes with PTFE-lined caps (Fisher Scientific, Pittsburg, PA, USA). Approximately 40mg of kidney tissue was transferred into a 2.0mL prefilled Bead Ruptor tube (2.8 mm ceramic beads; Omni International Kennesaw, GA). Samples were homogenized in 1mL of methanol:dicloromethane (1:2;v/v) in a Bead Ruptor (Omni International) for 50s (5.5 mps, 3 cycles, 10 s/cycle, 5s dwell time). The homogenates were transferred to glass tubes and diluted with methanol:dicloromethane (1:2; v/v) to 10mg/mL. Aliquots corresponding to 0.300mg of tissue homogenate were transferred to fresh glass tubes for LLE. Lipids were extracted using a modified methyl tert-butyl ether (mTBE) method (Matyash et al., 2008). Briefly, 1mL of water, 1 mL of methanol, and 2mL of mTBE were added to the glass tubes containing the sample. The mixture was vortexed and centrifuged at 2,671 g for 5 min. The organic phase was transferred to a fresh glass tube and spiked with 20µL of a 1:5 diluted Splash® Lipidomix® standards mixture (Avanti Polar Lipids, Alabaster, AL). Samples were dried under nitrogen and resuspended in 400 µl of hexane. The lipid profile analysis was performed by LC-MS/MS using a SCIEX QTRAP 6500+ (SCIEX, Framingham, MA) coupled to a Shimadzu LC-30AD (Shimadzu, Columbia, MD) high-performance liquid chromatography (HPLC) system. Separation was achieved in a 150×2.1 mm, 5 µm Supelco Ascentis silica column (Supelco, Bellefonte, PA. Samples were injected at a flow rate of 0.3 ml/min, starting with 2.5% solvent B (mTBE) and 97.5% Solvent A (hexane). The gradient was as follows: Solvent B was increased to 5% over 3 min and then to 60% over 6 min. Solvent B was decreased to 0% during 30 sec while Solvent C (90:10 (v/v) isopropanol-water) was set at 20% and increased to 40% during the following 11 min. Solvent C is increased to 44% over 6 min and then to 60% over 50 sec. The system was held at 60% solvent C for 1 min prior to re-equilibration at 2.5% of solvent B for 5 min at a 0.6 mL/min flow rate. Solvent D [95:5 (v/v) acetonitrile-water with 10 mM Ammonium acetate] was infused post-column at 0.03 ml/min. The column oven temperature was maintained at 25°C. Data was acquired in both positive and negative ionization mode using multiple reaction monitoring (MRM). The LC-MS/MS data was analyzed using MultiQuant software (SCIEX). The identified lipid species were normalized to their corresponding internal standard.

### Plasma NEFA Measurements

Plasma non-esterified fatty acid (NEFA) concentration was measured using a kit according to the manufacturer’s protocols (Wako Diagnostics). Briefly, 225 μL Reagent A was mixed in with 4 μL plasma in a 96 well plate and incubated at 37°C for 5 minutes. Reagent A was read at 560 and 670 nm. Then, 75 μL Reagent B was added, plate incubated at 37°C for 5 minutes and read at 560 and 670 nm. A standard of 1 mEq/L was used to calculate plasma NEFA concentrations.

### Plasma Creatinine Measurements

20 µL of sample serum was transferred into an Eppendorf tube where 20 µL of 5% trichloroacetic acid was added. The contents were vortexed for five seconds then centrifuged at 12,000 x g for 15 minutes at RT; the supernatant was recovered and placed into the CE sampling vial. The pellet was discarded. Creatinine values above 0.9 mg/dL were further diluted with LC-MS grade water and processed in the same manner as an undiluted, precipitated sample. Serum creatinine was calibrated from 0.010 mg/dL to 0.97 mg/dL at 214 nm based on peak area. All serum creatinine calibrants had a TCA percentage of 2.5 to simulate sample conditions.

### Thin Layer Chromatography

Kidney tissue was weighed, then homogenized via Dounce homogenizer in 2:1:0.8 of methanol: chloroform: water. Samples were incubated in a 37°C water bath for 1 hour. Chloroform and 1M KCl (1:1) were added to the sample, centrifuged at 3000 rpm for 2 min, and the bottom layer containing lipids was aspirated using a syringe. Lipids were dried using argon gas and resuspended in chloroform by weight (all samples normalized to 7mg tissue /10 μL Chloroform). Extracted lipids alongside serially diluted standard neutral lipids of known concentrations were separated on TLC plates using hexane: diethyl ether: acetic acid solvent. The TLC plate was air dried for 10 min, spray stained with 3% copper (II) acetate in 8% phosphoric acid and incubated at 145°C in the oven for 30 min to 1 hour to allow bands to develop for scanning and imaging. Neutral lipid (triglyceride) band intensity was quantified using Fiji/ImageJ software, and TAG concentrations were calculated from the standard curve generated with standard mixture.

### LD size and number quantification

Sections of Oil-Red-O stained kidneys were imaged and quantified on the Keyence microscope (BZX-800) at 60x magnification. Polarizer adaptor (N11599-00R-002) was used at 45° to allow best visualization of individual LDs. Color saturation was increased to maximum to allow better LD identification. All LD size and count measurements were done with help of the Keyence Hybrid Cell Count feature. Brightfield image type was selected, and double extraction target area was selected. Settings were optimized to ensure the first target area was each tubule, and second target area was each individual LD.

### LD isolation

Either 4 kidneys or 2 livers were harvested at 24 hours post stimulus and cut up into quarters. Tissues were rinsed 3 times in ice cold PBS with Roche protease inhibitor. Tissues were then homogenized in 5 mL of Buffer A (20 mM Tricine; pH 7.8 + 250 mM Sucrose) with Roche protease inhibitor with a Dounce type glass-teflon homogenizer on ice. Kidneys were homogenized at motor speed of 50 and livers at 40. An aliquot of homogenate was saved for quality control checks. The resulting homogenate was centrifuged at 100g for 30 minutes at 4°C. Following centrifugation, the top lipid layer was collected and added to the bottom of a 16 x 76 mm ultracentrifuge tube (355630; Beckman) preloaded with 4 mL Buffer B (20 mM HEPES; pH 7.4 + 100 mM KCl + 2 mM MgCl_2_). Kidney samples were ultracentrifuged using a SW 32Ti (32,000 RPM) rotor at 38,430g for 45 minutes at 4°C. Livers samples were first centrifuged at 3,000g for 45 minutes at 4°C to collect large LDs. Visible float fractions were collected in a 1.5-ml microcentrifuge tube as LD fraction #1 and remaining lower phase was ultracentrifuged using a SW 32Ti (32,000 RPM) rotor at 38,430g for 45 minutes at 4°C. Following ultracentrifugation, Float fractions were collected and added to a new 1.5-ml microcentrifuge tube (for kidneys) or added to LD fraction #1 Eppendorf tube (for Liver). LD cakes were concentrated by removing the bottom infranatants following repetitive centrifugations at 1000g (for livers) or 5000g (for kidneys) for 5 minutes at 4°C. Note the infranatant fraction is defined here as the non-LD float fraction containing other organelles.

### LD fraction de-lipidation and protein extraction

LD fractions were mixed with 1 ml of −20°C 100% acetone and stored at −80°C overnight to precipitate proteins. After overnight incubation, tubes were centrifuged at 20,000 g for 10 min at 4°C to pellet the proteins. The supernatant was removed and the protein pellet was subjected to three washes, each followed by the same centrifugation step listed above. The washes were performed with −20°C 100% acetone, 4°C 1:1 acetone:diethyl ether, and RT 100% diethyl ether. After the final wash, the supernatant was removed and the protein pellet was dried using nitrogen gas to remove residual solvent. The resultant dried pellet was resuspended in 37.5 μl of LD buffer (2% SDS + 1 M urea in PBS) and heated for 37°C for 1 hour accompanied by frequent vortexing every 15 minutes.

### Sample preparation and LC-MS/MS proteomics

For trypsin digestion and label-free MS, LD samples that met the quality control check were thawed at room temperature, mixed with 4X laemmli sample buffer (Biorad 1610747) + 100X Halt protease and phosphatase inhibitor (Thermo Scientific, 78443) + 2-Mercaptoethanol (MP Biomedicals Inc, 0219470580) and boiled at 95°C for 5 min. Samples were then loaded into 10% TGX Mini-PROTEAN 50 μL well gels and run for 0.5 cm into the gels. Gels were stained with 0.1% Coomassie BB R250 in 10% acetic acid and 50% methanol for 15 min, then destained for 1.5 h in 10% acetic acid and 50% methanol with >2 solvent changes; destain was then exchanged for milliQ H2O. Protein bands were cut from each lane, diced, and stored at 4°C for delivery to the Proteomics Core Facility at UT Southwestern Medical Center.

Samples were digested overnight with trypsin (Pierce) following reduction and alkylation with DTT and iodoacetamide (Sigma–Aldrich). Following solid-phase extraction cleanup with an Oasis HLB elution plate (Waters), the resulting peptides were reconstituted in 10 uL of 2% (v/v) acetonitrile (ACN) and 0.1% trifluoroacetic acid in water. 2 uL of each sample were injected into an Orbitrap Fusion Lumos mass spectrometer (Thermo) coupled to an Ultimate 3000 RSLC-Nano liquid chromatography systems (Thermo). Samples were injected onto a 75 μm i.d., 75-cm long EasySpray column (Thermo), and eluted with a gradient from 0-28% buffer B over 90 min. Buffer A contained 2% (v/v) ACN and 0.1% formic acid in water, and buffer B contained 80% (v/v) ACN, 10% (v/v) trifluoroethanol, and 0.1% formic acid in water. The mass spectrometer operated in positive ion mode with a source voltage of 2.5 kV and an ion transfer tube temperature of 300 °C. MS scans were acquired at 120,000 resolution in the Orbitrap and up to 10 MS/MS spectra were obtained in the ion trap for each full spectrum acquired using higher-energy collisional dissociation (HCD) for ions with charges 2-7. Dynamic exclusion was set for 25 s after an ion was selected for fragmentation.

Raw MS data files were analyzed using Proteome Discoverer v3.0 (Thermo), with peptide identification performed using Sequest HT searching against the mouse reviewed protein database from UniProt (downloaded January 28, 2022, 17062 entries). Precursor and fragment tolerances of 10 ppm and 0.6 Da were specified, and three missed cleavages were allowed. Carbamidomethylation of Cys was set as a fixed modification and oxidation of Met was set as a variable modification. The false-discovery rate (FDR) cutoff was 1% for all peptides. Peptide peak intensities were summed for all peptides matched to a protein for protein quantitation. PSMs were validated using the Percolator node within Proteome Discoverer.

### Immunoblotting

All samples were mixed with 4X laemmli sample buffer (Biorad 1610747) + 100X Halt protease and phosphatase inhibitor (Thermo Scientific, 78443) + 2-Mercaptoethanol (MP Biomedicals Inc, 0219470580) and boiled at 95°C for 5 min. Samples were then loaded into 4%–20% Mini-PROTEAN TGX stain-free polyacrylamide gels (Cat. No. 4568093, Bio-Rad), transferred onto PVDF membranes (Cat. No. 1704273, Bio-Rad), blocked in 5% milk in 1× Tris-buffered saline with 1% Tween for 1 h, and incubated with primary antibody overnight at 4°C. Anti-KIF16B (Santa Cruz sc-390309) was used at a concentration of 1:500, anti-PLIN2 (Proteintech 15294-1-AP) was used at a concentration of 1:1000, anti-ACSL1 (Proteintech 13989-1-AP) was used at a concentration of 1:1000, anti-CALNEXIN was used at a concentration of, anti-VDAC was used at a concentration of, anti-PLIN5 (Progen GP31) was used at a concentration of 1:2000, anti-PLA2 (abcam ab58375) was used at a concentration of 1:1000. Membranes were then washed and incubated with a secondary antibody for 1 h at room temperature at a concentration of 1:5000. Fluorescent secondary antibodies used were as listed: anti-mouse (Thermo fisher A10037), anti-rabbit (Jackson Immuno Research Labs 211602171), anti-guinea pig (Invitrogen A11073). Blots were imaged with ChemiDoc MP (Bio-Rad).

### Proteomic Analysis

For proteomic analysis of all conditions, protein abundancies were normalized to total ion count (TIC) and any proteins with a unique peptide count of ≤ 2 were excluded. Proteins had to be detected in at least three replicates within the datasets being compared to be included in the analysis. TIC-normalized protein abundances were used to graph **Figures 3e-f, Figures S3c, Figure 4d**, **Figure 6c and Table 1**

For kidney fast and IRI proteomic analysis an additional quality control step was performed. Since *ad libitum*-fed and uninjured sham kidneys exhibited minimal lipid droplet (LD) abundance, only proteins with a ≥2-fold increase in abundance in the fasting (or IRI) LD fraction relative to the corresponding fed (or sham) LD fraction were included in the analysis. For these comparisons, the mean protein abundances in the fed (or sham) LD fractions were subtracted from the corresponding abundances in the fasting (or IRI) LD fractions to account for background protein abundance. This dataset was used to graph **Figures 4b, c Figure S4b, c, Figure 6a and Table 2**

To compare experimentally identified lipid droplet (LD)-associated proteins with previously published LD proteomes, a literature review was conducted to identify studies reporting the isolation and proteomic characterization of LDs from various male mouse tissues. ChatGPT was used to help develop a Python literature-search script. The script searched PubMed, Google Scholar and Europe PMC for relevant literature and ranked papers by keywords such as “LD, proteomics, mouse tissue, diet, fasting, proteomic datasets”. Protein lists and associated datasets from selected publications were compiled and compared with the LD proteins generated in this study. Tissues used for comparisons were brown adipose tissue (BAT) ^87,88^, skeletal muscle^89^, white adipose tissue (WAT)^90^, heart tissue^91^ and small intestine tissue^92,93^.

Protein identifiers were standardized to facilitate comparisons across datasets, and a combined list of unique proteins was generated. For each dataset, protein presence or absence was recorded as a binary variable (TRUE/FALSE), generating a protein presence/absence matrix in which rows represented individual proteins and columns represented the respective datasets. An UpSet plot was generated in R to visualize the number of proteins unique to each dataset and those shared across specific combinations of datasets, including proteins common to all datasets.

For proteomic signature analysis, gene ontology (GO) enrichment analysis was performed to identify overrepresented biological processes, molecular functions, and cellular components. Protein domain enrichment and disease associations were also examined. Statistical enrichment was assessed using one-sided hypergeometric tests, with multiple-testing correction performed using the Benjamini–Hochberg method to calculate false discovery rates (FDR). Functional enrichment was evaluated against the Mus musculus protein-coding gene background, and terms with an FDR < 0.05 were considered statistically significant. For curated functional categories lacking suitable background gene counts, proteins were grouped according to shared biological functions without assigning enrichment statistics. To identify similarities with previously published proteomic datasets, the protein list was compared with publicly accessible studies identified through ProteomeXchange, OmicsDI, PubMed Central, and publications in journals including Nature and Cell. Where complete protein-level datasets were available, protein identifiers were harmonized and datasets were screened for shared proteins, with an overlap of ≥30% of the input protein list used to define significant dataset similarity. When complete protein-level data were unavailable, comparisons were performed at the functional level to identify shared enriched biological pathways, protein complexes, and organelle-associated modules. Pathway-level similarities were defined by the representation of common biological processes, whereas complex-level similarities were identified through the enrichment of proteins associated with the same molecular complexes or organelle systems. Comparisons based on pathway or complex similarity were distinguished from those supported by direct protein-level overlap. Because complete differential protein tables were not accessible for all published studies, exact protein-level overlap could only be evaluated for datasets with available protein lists.

### Quantification of mitochondria and lipid droplet contact sites

Transmission electron microscopy (TEM) was used to assess and quantify lipid droplet (LD)–mitochondrial interactions across experimental conditions. Approximately 300 TEM images were acquired per condition from multiple cells at approximately 10,000X. Images were collected from multiple cells to account for cellular variability and provide a representative assessment of LD–mitochondrial interactions within each experimental condition.

Following image acquisition, images were randomized and blinded prior to analysis. LD–mitochondrial interactions were subsequently quantified by manually examining each image and counting the number of LDs associated with mitochondria. An LD–mitochondrial contact site was defined as a region of direct physical interaction between the mitochondrial membrane and the LD surface, rather than simple spatial proximity. Additionally, mitochondrial morphology was considered when evaluating contact sites, with particular attention to whether the mitochondrial membrane conformed to or followed the curvature of the LD surface. This criterion was used to further distinguish apparent physical contact from incidental proximity between the two organelles.

### Immunoprecipitation of Tagged Mitochondria

Proximal tubule specific mitochondria were isolated as previously described^50^. All steps were performed at 4°C or on ice. Mouse renal tissue was homogenized with a Glas-Col homogenizer (099C K54) at 4,000 RPM in 1 mL of mitochondrial isolation buffer (5 mM HEPES, 70 mM sucrose, 220 mM mannitol, 5 mM MgCl2, 10 mM KH2PO4, 1 mM EGTA, 1% fatty acid free BSA, pH 7.2). Homogenates were centrifuged for 5 min at 1,000 g. Supernatant (1 mL) was incubated with 30 μL of anti-HA beads (Cat. No. 88837; Thermo Scientific) for up to 10 min (3 min minimum) with rotation at 4°C. HA-bead-bound mitochondria were washed two times with 1 mL of assay buffer, followed by mitochondrial respiration assay.

### Mitochondrial Respiration Assay

Mitochondrial respiration was measured using the Agilent Seahorse (Seahorse XFe96 Extracellular Flux Analyzer) via the UT Southwestern Children’s Medical Center Research Institute Metabolomics Core. An aliquot of isolated mitochondria, bound to HA-beads was evaluated for protein concentration using the DC Protein Assay kit (Bio-Rad). 2.5 μg/well of mitochondria were then resuspended in 20 μL of mitochondrial isolation buffer and plated onto a 96-well plate for fatty acid oxidation using 40 μM palmitoyl-CoA/0.5 mM carnitine/1 mM malate. After plating mitochondria, the 96-well plate with added mitochondria was centrifuged for 2 min at 2,700 g at 4°C. Buffer with or without substrate mixture (130 μL) was added to each well using four technical replicates per sample. Oxygen consumption rate (OCR) was measured as follows: baseline measurements were taken for 6 min; followed by treatment with 4 mM adenosine diphosphate (ADP) and measurement for 3 min; followed by treatment with 2 μM oligomycin and measurement for 5 min; followed by treatment with 2 μM CCCP and measurement for 3 min; followed by treatment with 2 μM antimycin A. Subsequent analysis was performed using the Agilent Wave XF Software v. 2.6.1. OCR of samples without substrate mixture (isolation buffer only) was considered background activity and was subtracted from OCR of respective samples with substrate. Maximum respiratory capacity was calculated by subtracting the non-mitochondrial OCR (after antimycin A treatment) from the maximum OCR (after CCCP treatment). The respiratory control ratio was calculated by dividing the ADP-stimulated OCR (after ADP treatment) by the proton leak associated OCR (after oligomycin treatment). Spare capacity ratio was calculated by dividing the maximum OCR (after CCCP treatment) by the basal OCR.

