## Supplemental Figures for "Kidney injury stimulates compositionally distinct lipid droplets in the proximal tubule"

*Figure S1*

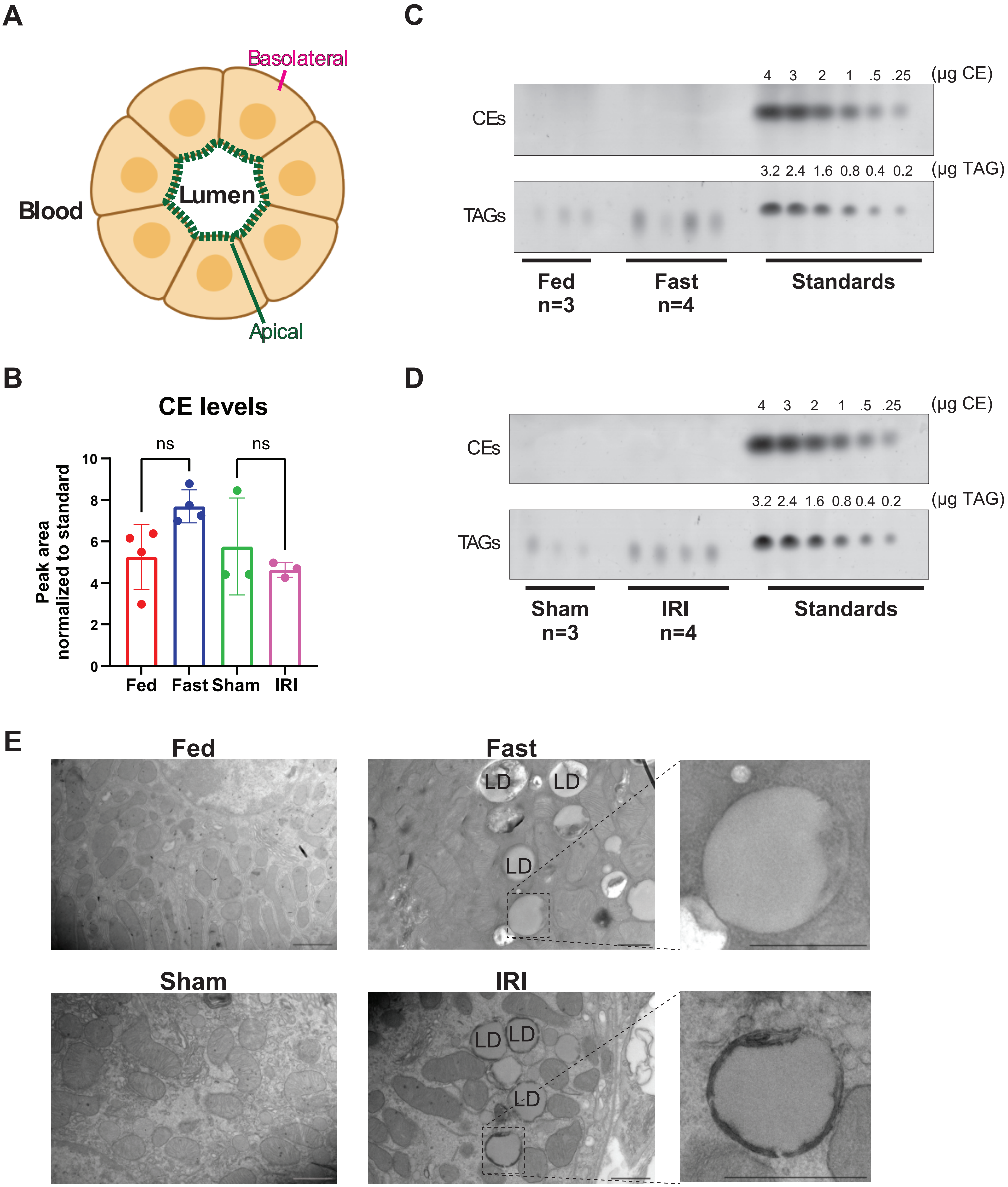

A
Basolateral
Blood
Lumen
Apical
B
CE levels
ns
ns
Peak area normalized to standard
10
8
6
4
2
0
Fed
Fast
Sham
IRI
C
4 3 2 1 .5 .25 (µg CE)
CEs
3.2 2.4 1.6 0.8 0.4 0.2 (µg TAG)
TAGs
Fed n=3
Fast n=4
Standards
D
4 3 2 1 .5 .25 (µg CE)
CEs
3.2 2.4 1.6 0.8 0.4 0.2 (µg TAG)
TAGs
Sham n=3
IRI n=4
Standards
E
Fed
Fast
LD
LD
LD
Sham
IRI
LD
LD
LD

*Figure S2*

**A**

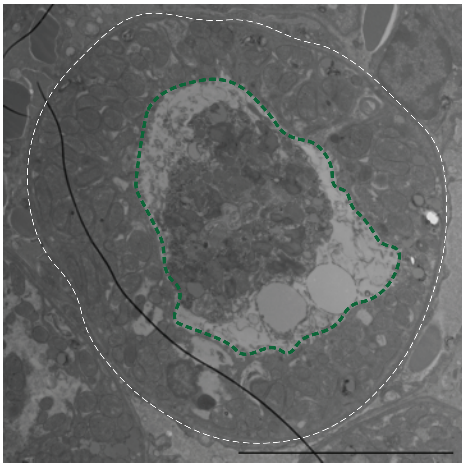

**B**

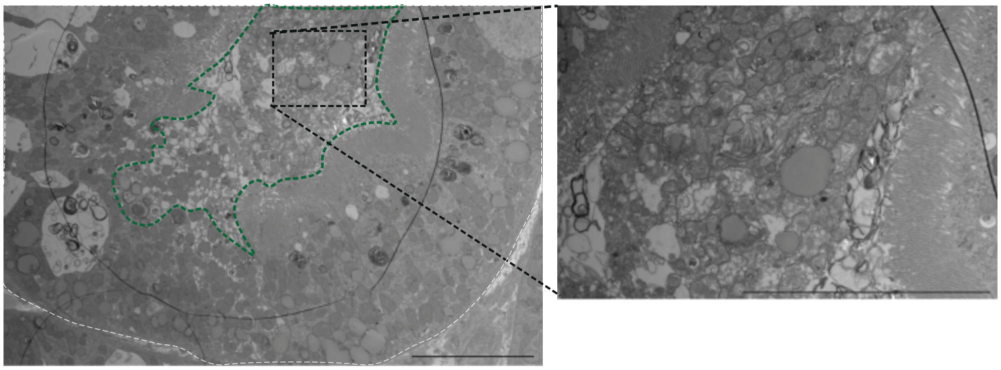

**C**

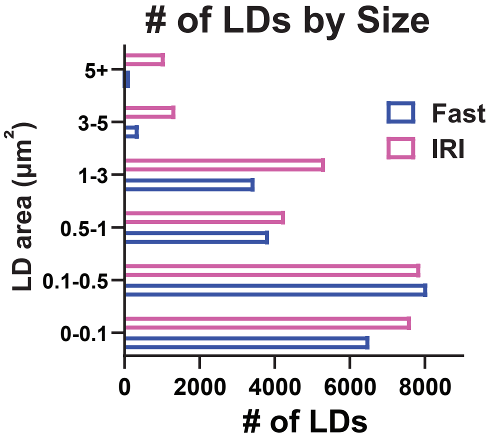


**D**

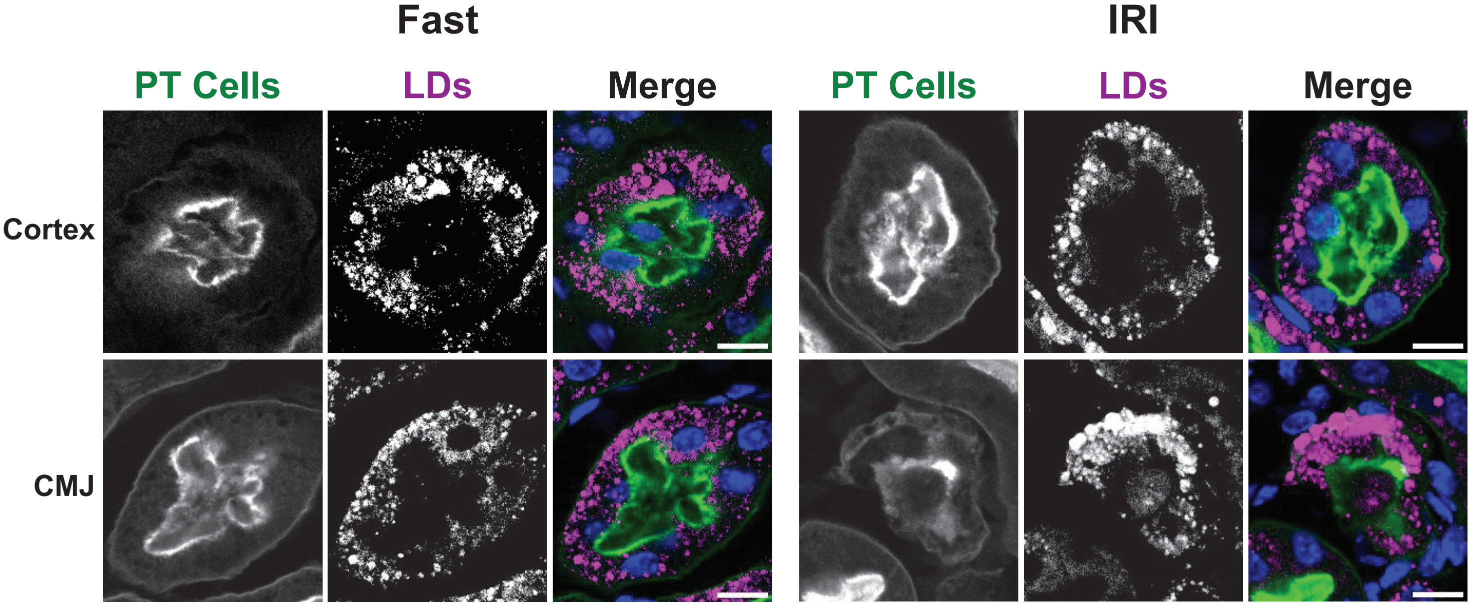

*Figure S3*

**A**

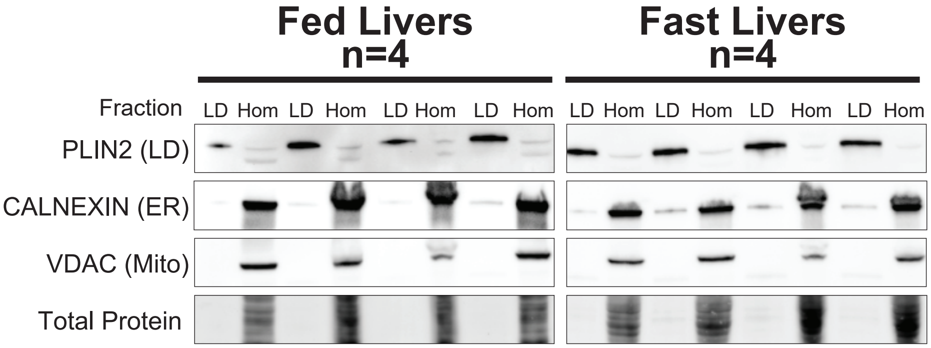


**B**

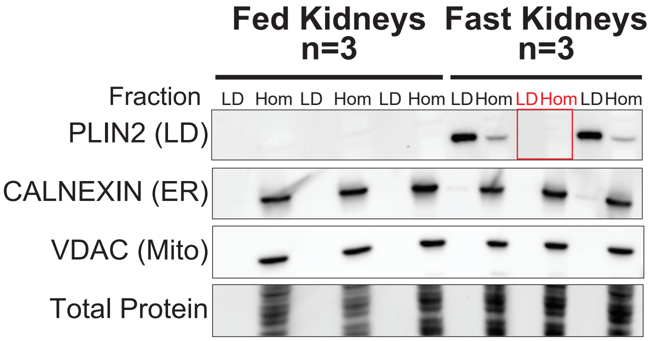


**C**

| Study or dataset | Organism | Tissue or cell type | Experimental comparison | Shared pathways or complexes | Confidence level |
| --- | --- | --- | --- | --- | --- |
| Mouse Hepatic Lipid Droplet Proteome under Fasting and Re-Feeding | Mus musculus | Liver; hepatic lipid droplets | 24 h fasted vs 24 h fasted + 6 h re-fed | Lipid droplets, lipid metabolism, mitochondrial/peroxisomal proteins | High for pathway/module |
| Every-other-day fasting liver and plasma proteome | Mus musculus | Liver and plasma | Every-other-day fasting vs ad libitum | Mitochondrial beta-oxidation, lipid/cholesterol metabolism | High for pathway |
| Mitochondrial-related proteomic changes during obesity and fasting | Mus musculus | Liver and skeletal muscle | Obesity and fasting comparisons | Mitochondrial metabolism and respiratory proteins | Moderate |
| Cysteine redox proteomics in high-fat-fed and fasted liver | Mus musculus | Liver | Fasted and high-fat-fed cysteine-redox states | Fatty-acid/carbohydrate metabolism, PPAR/insulin, respiratory redox | Moderate |
| Liver phosphoproteomics after AgRP-neuron activation | Mus musculus | Liver | AgRP activation ± NPY; nutrient-deprivation signaling | Autophagy, beta-oxidation, hepatic metabolic rewiring | Moderate |
| mTORC2-NDRG1-Cdc42 axis couples fasting to mitochondrial fission | Mus musculus | Mouse tissues/cells | Fasting/lipid availability with pathway perturbations | Mitochondrial fission, respiration, lipid metabolism, cytoskeleton | Moderate |
| Fasting-sensitive SUMO switch on Prox1 | Mus musculus | Liver/hepatocytes | Ad libitum, fasted and re-fed with Prox1 perturbation | Cholesterol, bile-acid detoxification, xenobiotic handling | Moderate |
| Fasting-induced Rab30 secretory-pathway network | Mus musculus | Liver/hepatocytes | Fasting and fatty-acid-oxidation perturbation; proximity labeling | Golgi, vesicle transport, secretory machinery, lipid metabolism | Moderate |
| Starvation-responsive metabolic network time course | Mus musculus | Liver | Starvation time course in healthy and ob/ob mice | Starvation metabolism and phosphoregulation | Moderate |
| Rat liver unrestricted feeding vs food restriction | Rattus norvegicus | Liver | Unrestricted feeding vs food restriction | Proteostasis and nutrient-stress adaptation | Low–moderate |

**D**

**Liver LD protein signatures**

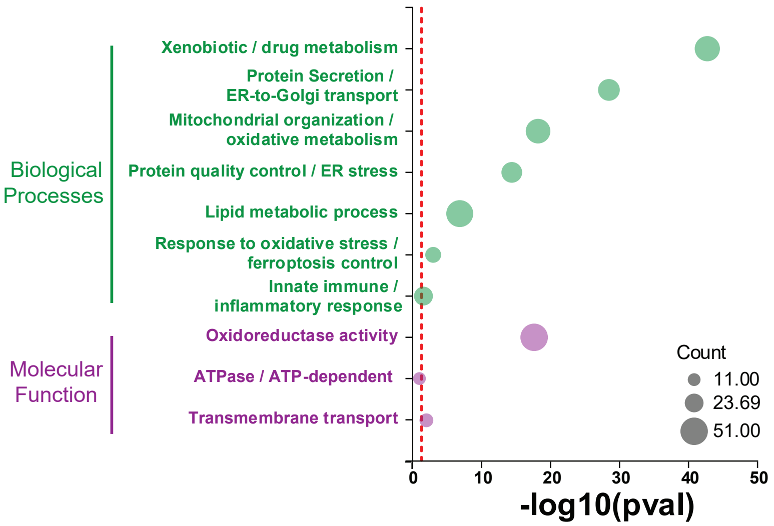


**E**

**Kidney LD protein signatures**

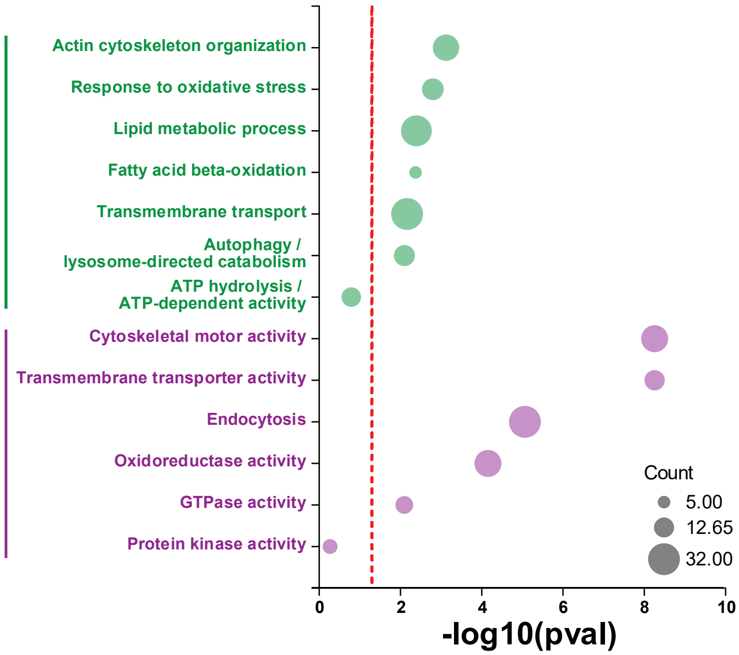

*Figure S4*

**A**

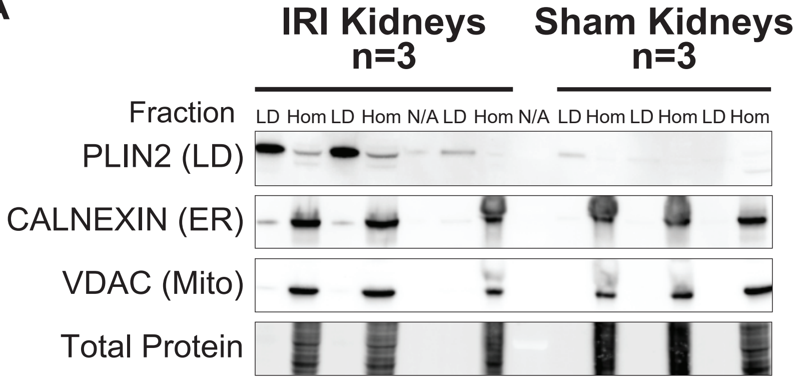


**B**

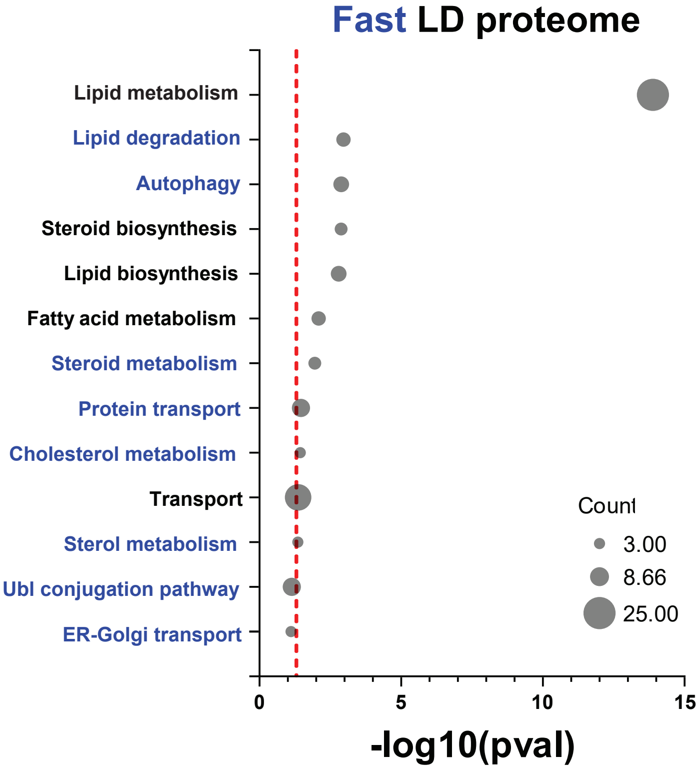


**C**

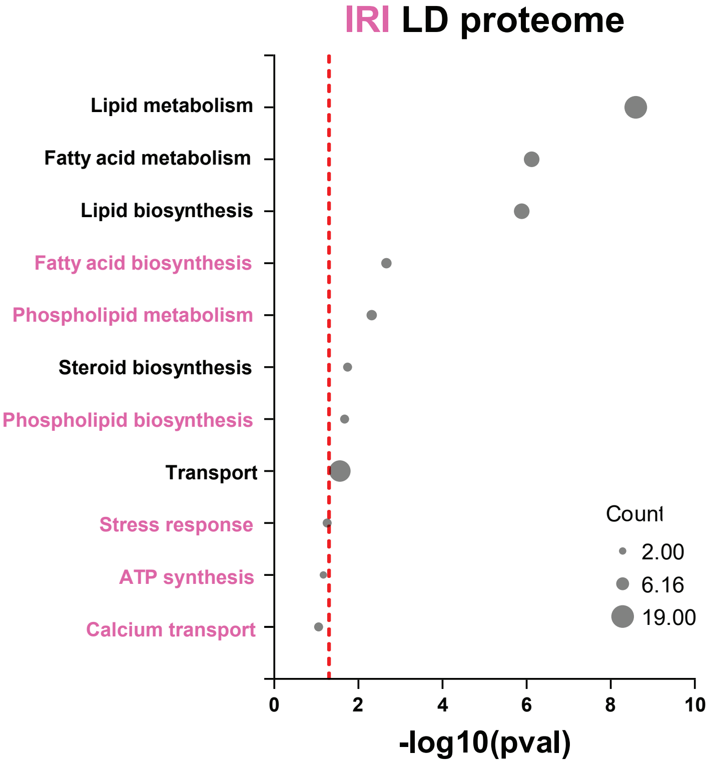


**D**

| Pathway | Fast LD proteins | IRI LD proteins |
| --- | --- | --- |
| Steroid Biosynthesis | **LSS,** HSD17B7, HSD17B11, NSDHL | **LSS,** TECR, CYP51A1 |
| Lipid Biosynthesis | **LSS,** PTGS1, HSD17B7, HSD17B11, ABHD5, NSDHL | **LSS,** LCLAT1, HACD3, AGPAT3, TECR, CYP51A1, HACD2, LPCAT3, PLA2G4A |
| Fatty Acid Metabolism | **ACSL3,** PTGS1, CYP2E1, ABHD5, ALDH3A2 | **ACSL3,** HACD3, ACSM3, TECR, ACSL4, ACADM, PLA2G4A, HACD2, ACOX2 |
| Transport | **MIA3, ITPR1, ITPR2,** RAB2A, VP13CA, RAB1B, RAB7A, SLCO1A1, PLIN3, RAB11B, RAB18, KIF16B, ATG2A, RAB14, DYNC1H1 | **MIA3, ITPR1, ITPR2,** SLC22A2, CYC1, MTCH2, SURF4, SLC3A2, ESYT1, NDUFS1, SDHB, PKD2, ATP13A1, ATP5F1C, RRBP1, EPB41I2, ATP5PO |

*Figure S5*

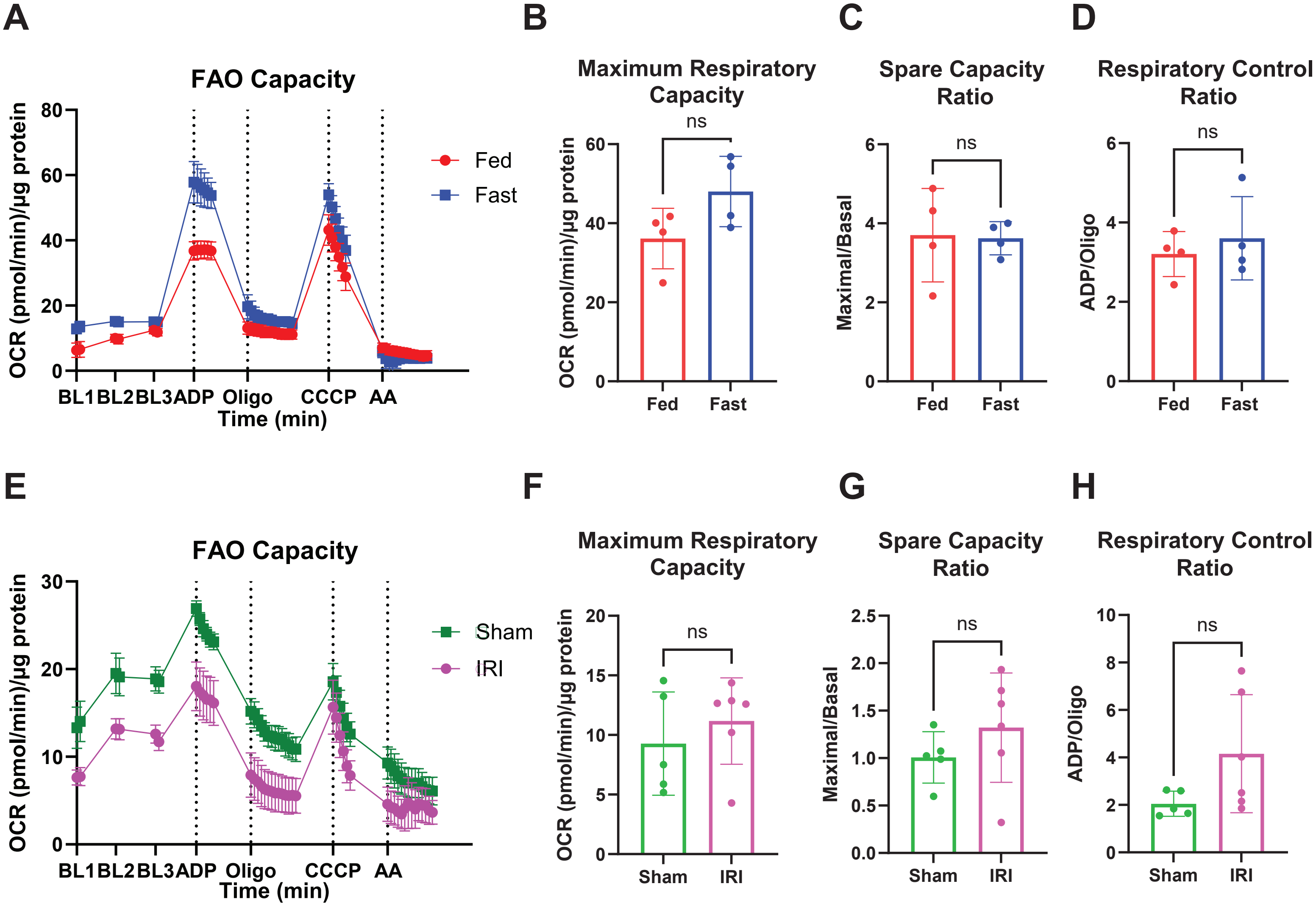

A
FAO Capacity
OCR (pmol/min)/µg protein
80
60
40
20
0
BL1
BL2
BL3
ADP
Oligo
CCCP
AA
Time (min)
Fed
Fast
B
Maximum Respiratory Capacity
OCR (pmol/min)/µg protein
60
40
20
0
ns
Fed
Fast
C
Spare Capacity Ratio
Maximal/Basal
6
4
2
0
ns
Fed
Fast
D
Respiratory Control Ratio
ADP/Oligo
6
4
2
0
ns
Fed
Fast
E
FAO Capacity
OCR (pmol/min)/µg protein
30
20
10
0
BL1
BL2
BL3
ADP
Oligo
CCCP
AA
Time (min)
Sham
IRI
F
Maximum Respiratory Capacity
OCR (pmol/min)/µg protein
20
15
10
5
0
ns
Sham
IRI
G
Spare Capacity Ratio
Maximal/Basal
2.5
2.0
1.5
1.0
0.5
0.0
ns
Sham
IRI
H
Respiratory Control Ratio
ADP/Oligo
10
8
6
4
2
0
ns
Sham
IRI

*Figure S6*

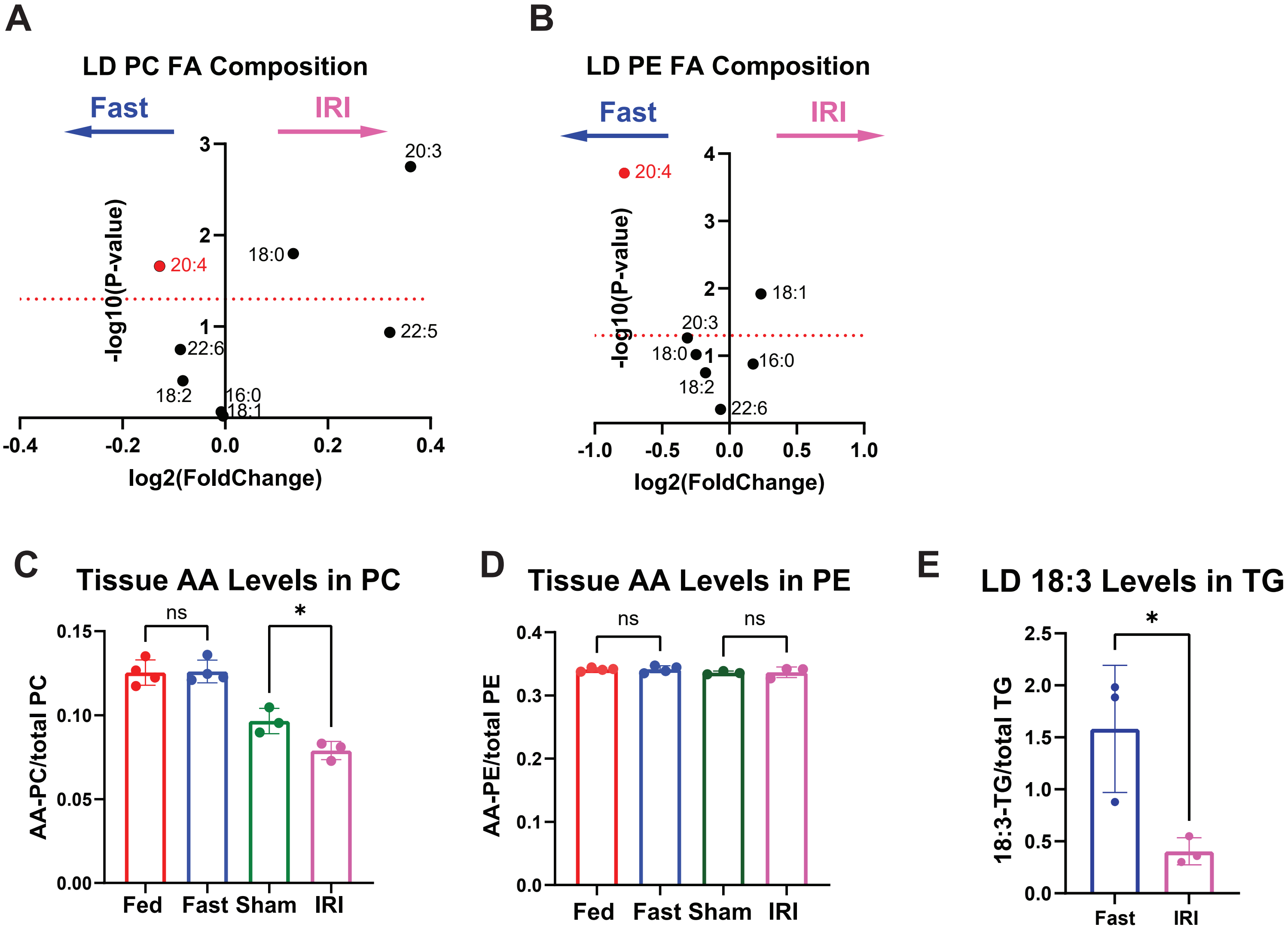

A
LD PC FA Composition
Fast
IRI
-log10(P-value)
3
2
1
20:3
18:0
20:4
22:5
22:6
18:2
16:0
18:1
-0.4
-0.2
0.0
0.2
0.4
log2(FoldChange)
B
LD PE FA Composition
Fast
IRI
-log10(P-value)
4
3
2
1
20:4
18:1
20:3
18:0
16:0
18:2
22:6
-1.0
-0.5
0.0
0.5
1.0
log2(FoldChange)
C
Tissue AA Levels in PC
ns
*
AA-PC/total PC
0.15
0.10
0.05
0.00
Fed
Fast
Sham
IRI
D
Tissue AA Levels in PE
ns
ns
AA-PE/total PE
0.4
0.3
0.2
0.1
0.0
Fed
Fast
Sham
IRI
E
LD 18:3 Levels in TG
*
18:3-TG/total TG
2.5
2.0
1.5
1.0
0.5
0.0
Fast
IRI
